# Mapping brain mitochondrial DNA ageing

**DOI:** 10.64898/2026.12.09.772263

**Authors:** Alistair P. Green, Ferdinando Insalata, Emre Fertan, Zoe Golder, Yu Nie, Maria Grazia Spillantini, Patrick F. Chinnery, Nick S. Jones

**Author notes:** These authors contributed equally (Alistair P. Green, Ferdinando Insalata, Emre Fertan, Zoe Golder).

## Abstract

We provide the first large-scale single-cell mapping of the accumulation of mitochondrial DNA mutations in ageing brains. Combining 28,522 newly generated single-cell transcriptomes from 7 mice and 4 naked mole rats with publicly available datasets, we use a total of more than 7.1 million cells from 343 animals across three sequencing modalities, including new Oxford Nanopore Technology data. We find that over 95% of mtDNA mutations are found in less than 1% of cells (low-prevalence), making them invisible to bulk sequencing. These mutations accumulate in a co-ordinated manner across cell-types and by 24 months, a macroscopic fraction of mouse brain cells carry a low-prevalence homoplasmic mutation. In age-matched animals, naked mole-rat microglia showed markedly lower levels of heteroplasmic mutations than mouse microglia, suggesting that mutation accumulation proceeds at a slower pace in a longer-lived organism. Calibrating based on levels of mtDNA mutations near homoplasmy we predict a naked mole-rat lifespan of 33 years, a figure compatible with recent experiments. Despite widespread accumulation of low-prevalence mutations, we find little evidence of selection against them, in contrast to those mutations shared across larger numbers of cells, which show clear signatures of purifying selection. We further find that low-prevalence mutations co-occurred in the same mitochondrial gene in a cell 60% more often than expected by chance, with co-occurring mutations having similar heteroplasmy; the two effects were more pronounced for transversion mutations compared to transitions. Linking mtDNA mutations to gene expression revealed titration-like burden-dependent transcriptional alterations: higher heteroplasmy and multiple mutations were associated with more pronounced transcriptional shifts, characterised by downregulation of metabolic, lysosomal and endocytic pathways.

## 2 Introduction

Healthy brain ageing is marked by extensive molecular, metabolic and cellular remodelling [1, 2, 3]. Across neuronal and glial populations, the capacity to maintain homeostasis and respond to physiological stress progressively declines [4]. Among the interconnected hallmarks of ageing, mitochondrial dysfunction and genomic instability are particularly relevant to the brain, where many cell types are long-lived and perform energetically demanding signalling and homeostatic functions dependent on mitochondrial ATP synthesis [5]. However, the processes through which mitochondrial genomic integrity changes across cell types during healthy brain ageing remain incompletely understood.

Somatic mutations in mitochondrial DNA (mtDNA) represent a potential mechanistic link between mitochondrial dysfunction and genomic instability. Experimental mouse models with a proofreading-deficient polymerase show elevated burdens of mtDNA point mutations and have reduced lifespan, with progeroid features across multiple tissue types [6, 7]. Maternally inherited pathogenic mtDNA mutations cause various disease phenotypes, but the functional relevance of somatic mtDNA mutations remains under-explored [8]. Because each cell contains many copies of mtDNA molecules, mutant and wild-type genomes can coexist at varying heteroplasmy levels. A defining feature of mitochondrial genetics is the threshold effect, whereby the functional consequences of a pathogenic variant may remain limited at low heteroplasmy but become increasingly pronounced once the proportion of mutant genomes exceeds a context-dependent level [9]. This suggests that the consequences of somatic mtDNA mosaicism depend not only on whether a mutation is present, but also on its intracellular abundance and the cumulative mutational burden of the cell. The burden and distribution of somatic mtDNA mutations may differ among tissues according to the rates at which variants arise, undergo intracellular drift, are removed through mitochondrial turnover, or expand within cells and cellular lineages [10, 11]. These dynamics are strongly context dependent: pathogenic variants can undergo purifying selection in some proliferative lineages, yet persist or expand in other cellular environments [12, 13, 14]. However, how these processes vary between cell types within the same tissue, particularly during ageing, remains poorly understood.

Age-associated increases in mtDNA point mutations and deletions have been documented in human and mouse brain using bulk duplex sequencing, large bulk cohorts, and low-throughput single-cell assays [15, 16, 17, 18, 19]. However, bulk measurements average across cells making intracellular heteroplasmy inaccessible, and earlier single-cell assays lacked the scale and molecular annotation required to reconstruct cell-type-specific distributions of mutation prevalence and heteroplasmy [9, 20]. Recent single-cell genomic and transcriptomic methods now permit mtDNA variation to be resolved jointly with cell identity and transcriptional state [21, 22, 13, 23, 24]. In the brain, inherited mtDNA disease models have demonstrated progressive heteroplasmy variance of specific tissue-wide mutations [25], but the accumulation and intracellular distribution of the likely most common mutations type, somatic mutations unique to single cells, remains poorly characterised including across cell types. These studies have revealed a substantial population of low-prevalence mutations that is obscured at the tissue level, but how this component of mitochondrial genetic mosaicism changes across brain cell types during ageing remains unknown.

Here, we present 28,522 newly generated single-cell transcriptomes from 11 animals – seven mice and four naked mole rats – including 16,742 cells profiled using Oxford Nanopore Technology and 11,780 using 10x Chromium. We integrate these data with 7,123,012 publicly available 10x Chromium profiles from 317 mice in the Allen Brain Cell Atlas [26] and 21,000 more deeply profiled Smart-seq2 cells from 15 mice in Tabula Muris Senis [27]. Altogether, our study encompasses 7,172,534 cells from 343 animals across three complementary sequencing modalities to characterise somatic mitochondrial genetic mosaicism across the ageing mouse brain.

We resolve age-associated changes in mutation prevalence and heteroplasmy across distinct brain cell types, determine how the mutational spectrum varies with cell type and age, test for evidence of selection on protein-altering variants, and identify altered transcriptional states associated with somatic mtDNA mutation burden. Finally, we extend this analysis to the long-lived naked mole-rat, showing that at 24 months, naked mole-rats carry a markedly lower somatic mtDNA mutation burden than chronologically age-matched mice. Together, these analyses characterise the accumulation, selection and transcriptional correlates of single cell mtDNA variation during healthy brain ageing and reveal that mutation burden differs markedly between species in a manner consonant with lifespan.

## 3 Results

### 3.1 Low-prevalence mutations dominate the brain mutational landscape and accumulate through life

To characterise the mutational landscape of mitochondria in the ageing mouse brain, we adopted a multimodal approach to the transcriptome, generating 8,522 single-cell transcriptomes from 11 animals (seven mice and four naked mole rats), sequenced with our own combined 10x/ONT pipeline to provide high-throughput long-read coverage of the mitochondrial genome (see Methods, Fig. 1A). We supported these data with 7,172,534 brain cells taken from publicly available Smart-seq2 and 10x RNA sequencing datasets.For each mutation we quantified its heteroplasmy (fraction of mutant mtDNA within a cell) and prevalence (fraction of cells within an individual donor carrying the mutation). Heteroplasmy was approximated empirically by the fraction of reads carrying the mutation, and we filtered mutations depending on sequencing depth so as to reduce false positives coming from PCR and sequencing (see Methods).

**Figure 1:**
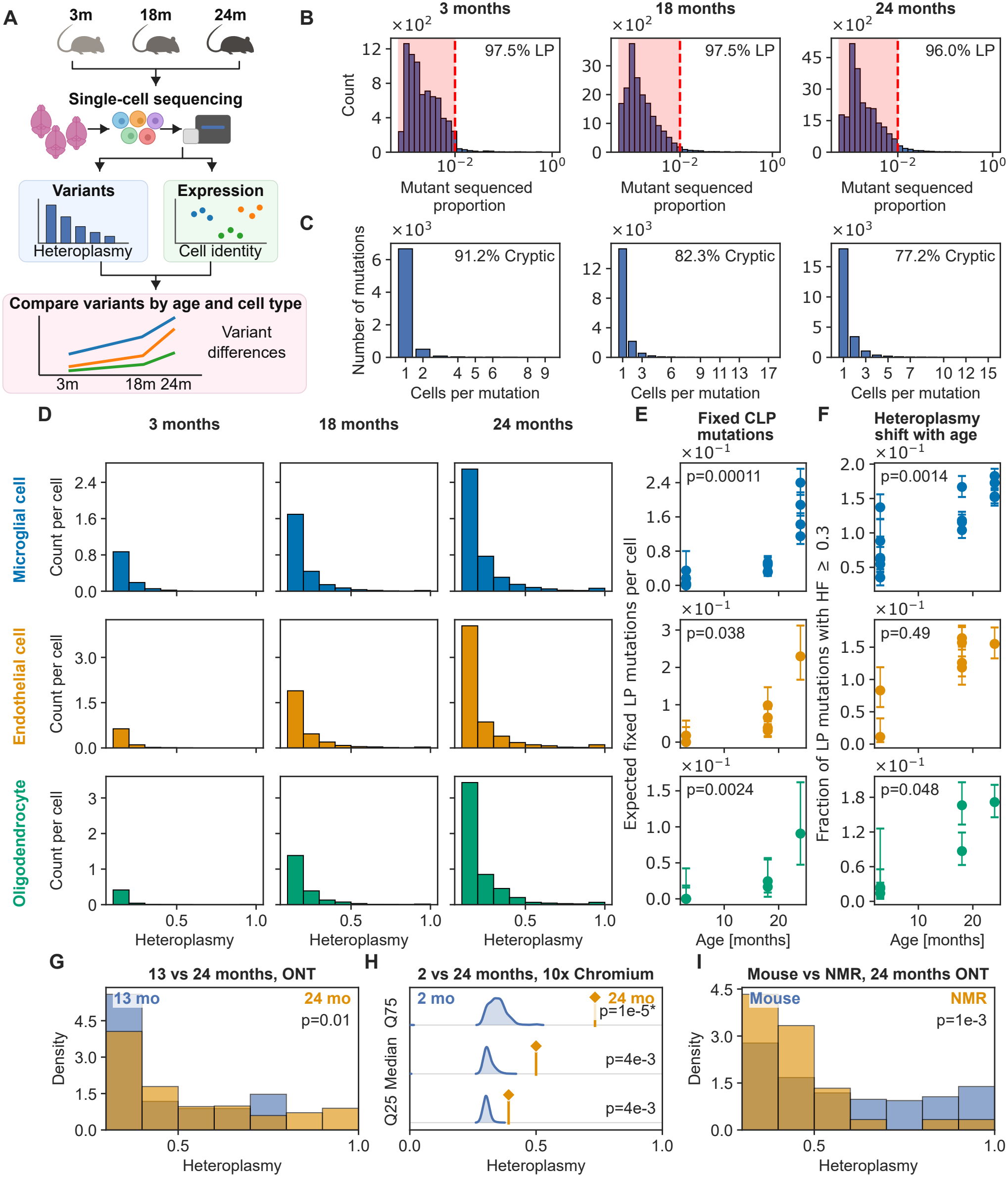
Low-prevalence (LP) mtDNA mutations make up the majority of mutations in the brain and accumulate with age. A) We take single-cell RNA sequencing of mouse brains, perform variant calling and expression matrix construction to analyse the mtDNA mutational landscape and its potential association with gene expression. B) Histogram of the prevalence of all unique mutations across all cells. Across all ages, over 95% of mutations occur at low prevalence (LP, *<* 1%). C) Within LP mutations, the majority of mutations are cryptic (occur in exactly 1 cell), though this percentage reduces with age. D) Heteroplasmy distributions in three major cell types across three ages show an accumulation of cryptic and low-prevalence (CLP) mutations over time, both in number and heteroplasmy. E) CLP mutations at or near fixation accumulate non-linearly with age in three major cell types (p-values shown are Spearman R correlation and Benjamini Hochberg corrected). F) The proportion of detected mutations above 30% heteroplasmy increases with age for 2 of the 3 major cell types (p-values shown are Spearman R correlation and Benjamini Hochberg corrected). G) CLP mutations called with Oxford Nanopore sequencing show significantly higher heteroplasmy in 24-month-old mice than in 13-month-old mice. H) In 10x Chromium data, the three quartiles of the heteroplasmy distribution in five 24-month-old mice are all significantly higher than in draws of five 2-month-old mice, from the 311 animals of the filtered dataset in Ref. [26]; *p* values are Holm-adjusted. I) In brain microglia, CLP mutations called via Oxford Nanopore sequencing show significantly higher heteroplasmy in 24-month-old mice than in age-matched naked mole-rats.

In Fig. 1B-F we start by reporting the results of our analyses on the brain cells of the publicly available Tabula Muris Senis Smart-seq2 dataset [27]. Though not long-read it, like our ONT data, does provide full length coverage of the transcriptome. We set a minimum mtDNA read depth of 200, and considered variants with heteroplasmy at least 10% to control for variants introduced by PCR amplification and sequencing. We defined a variant’s prevalence as the proportion of cells carrying the variant. Across all cell types combined, we found that the majority (*>*95% across all age groups) of unique mutations in the brain were made up of low-prevalence mutations (LP, prevalence *<* 0.01) (Fig. 1B, 83-97% when disaggregated by cell types). Of these LP mutations, over 75% were cryptic (appearing in only one cell) with the percentage of cryptic mutations decreasing with age, potentially due to cells with mutations replicating and spreading to low prevalences through the tissue (Fig. 1C). These rare mutations would be invisible in conventional bulk sequencing analyses because their low prevalence places them below the variant calling thresholds, highlighting the unique ability of single-cell approaches to resolve this predominant class of age-associated mtDNA mutations.

Having established that cryptic and low-prevalence (CLP) mutations dominate the mutational landscape of the brain across all cell types considered, we next asked whether their low prevalence across cells also reflected low intracellular heteroplasmy or whether these mutations could reach high heteroplasmy within the cells that carry them. The aggregated mtDNA heteroplasmy distributions of the three ages (3, 18 and 24 months) across the three most abundant cell types (microglia, endothelial and oligodendrocytes) showed an increase in the number of detected CLP mutations per cell with age across a broad range of heteroplasmies (Fig. 1D). This is predicted by our theory, developed in Refs. [28, 23, 24]. Because many mitochondrial defects manifest only after a mutation’s heteroplasmy crosses a certain threshold, and some pathogenic mutations reach homoplasmy (100% heteroplasmy), we next examined how the number of homoplasmic mutations varied with age. The estimated number of homoplasmic variants per cell, normalised to the full mitochondrial genome, also increased significantly with age across all three cell types, with 10 − 20% of cells expected to carry a fixed variant by 24 months compared with *<* 5% at 3 months (Fig. 1E). To determine whether ageing was also associated with a greater representation of high-heteroplasmy mutations more broadly, we calculated the proportion of CLP mutations exceeding 30% heteroplasmy independently within each donor. Consistent with this pattern, the proportion of CLP mutations exceeding 30% heteroplasmy increased significantly with age in microglia and oligodendrocytes, and though the same trend was observed in endothelial cells the increase was not significant (Fig. 1F). By late life, microglia, endothelial cells and oligodendrocytes, despite their distinct developmental origins and mtDNA copy numbers all have similar levels of mutation above 30% heteroplasmy by late-life: this corroborates a similar effect of apparently convergent timescales seen in 11 diverse cell types including blood cells, fibroblasts and stem cells [24]. These analyses indicate that ageing is accompanied not only by an increasing number of rare mtDNA mutations but also by progressive expansion of individual mutations within individual cells towards high heteroplasmy levels.

Next, to strengthen these findings, we present results we generated using orthogonal RNA sequencing techniques: single-cell Oxford Nanopore Technologies (ONT) and 10x Genomics Chromium single-cell RNA sequencing (see Methods 5.3). These technologies have a higher throughput, and through the ONT a high breadth of coverage, but have a lower depth of coverage; therefore, we set a minimum depth threshold of 10 deduplicated reads and only consider CLP mutations with at least 30% heteroplasmy, effectively requiring at least 3 deduplicated reads supporting a variant.

We first generated single-cell ONT sequencing data from two 13-month-old mice and five 24-month-old mice in order to compare the heteroplasmy distributions of CLP mutations. In accord with our analysis using Smart-seq2 data, we found that the heteroplasmy distribution of the older mice was significantly shifted towards higher heteroplasmies (Fig. 1G). In particular, 9% of CLP mutations in the older mice exceeded 90% heteroplasmy whereas CLP mutations detected in the middle-aged mice had heteroplasmy of at most 80%, showing that mutations can take longer than a year to spread to high heteroplasmies in mice.

We next sought to make use of the Allen Brain Cell Atlas, comprising over 7 million cells from 311 2-month-old mice [26], to corroborate our findings with an additional sequencing technique. We compared this reference generated with single-cell 10x RNA sequencing to our own 24-month-old mice sequenced with the same technique. We repeatedly drew five 2-month-old mice randomly from the Allen Brain Cell Atlas, calculating heteroplasmy quartiles after pooling their CLP mutations, and compared the aggregated heteroplasmy distribution of our five 24-month-old mice. All three quartiles were significantly higher in the older group after Holm correction, consistent with the age-associated differences observed in Fig. 1D-G. Supplementary Fig. S4 and Section S4 show that these heteroplasmy differences are not driven by differences in cell-type composition. These results from 10x, ONT and Smart-seq2 datasets provide evidence that our findings are not due to sequencing artefacts introduced by any one sequencing technique.

Previous comparative studies have identified an inverse relationship between somatic mutation accumulation and species lifespan, including preliminary evidence for a similar relationship in mitochondrial DNA [29]. If levels of mtDNA mutation are linked to ageing rate, it is reasonable to hypothesise that a longer-lived but similarly sized organism would have a lower level of mtDNA mutations when compared to age matched late-life mice. We thus performed the first single-cell characterisation of somatic mtDNA mutations in the naked mole-rat brain, using single-cell ONT sequencing on brain microglia from 24-month-old naked mole-rats and comparing the heteroplasmy distribution of their mutations to that of the microglia of our previously sequenced, age-matched mice. Within the cohorts examined, the heteroplasmy distribution of the naked mole-rat was shifted towards lower heteroplasmy values relative to that of the mice (Fig. 1I), with only 3% of CLP mutations in the naked mole-rat exceeding 90% heteroplasmy, compared with 14% in the mice. We also observed significantly fewer mutations in naked mole-rats compared with mice, with a 72% lower mutation rate in naked mole-rats. Taken together, these results indicate that naked mole-rats have approximately 17-fold fewer mutations exceeding 90% heteroplasmy than age-matched mice. Assuming a constant rate of accumulation of these high-heteroplasmy mutations, this would suggest that naked mole-rats would reach a comparable homoplasmic CLP mutational burden to 24-month-old mice at approximately 33 years of age. The latest released study reported a Kaplan–Meier survival estimate of 55.5% at 31 years [30]. This would imply a striking concordance between the accumulation of high-heteroplasmy mitochondrial mutations and species longevity.

### 3.2 Low-prevalence mutations show little evidence of being subject to selective pressure

Having established that this previously unexamined mutational burden accumulates with age, we next asked if this accumulation is shaped by selection. Using the full-length Smart-seq2 Tabula Muris Senis dataset, we first characterised the mutational spectrum, as differences in substitution-specific mutation probabilities must be accounted for when testing for selection on coding mutations. We found that, as observed in bulk studies, across all cell types and ages, the mutational spectrum of cryptic mutations was dominated by transitions, which account for the majority of mutations above 10% heteroplasmy (Fig. 2A). These mutations have been associated predominantly with replication-associated errors and deamination, whereas certain transversions, particularly G*>*T/C*>*A substitutions, have been linked to oxidative DNA damage [31, 32]. Despite this strong bias towards transitions, both transitions and transversions increased with age, suggesting that the age-associated mutation accumulation is not restricted to the more abundant transition mutations.

**Figure 2:**
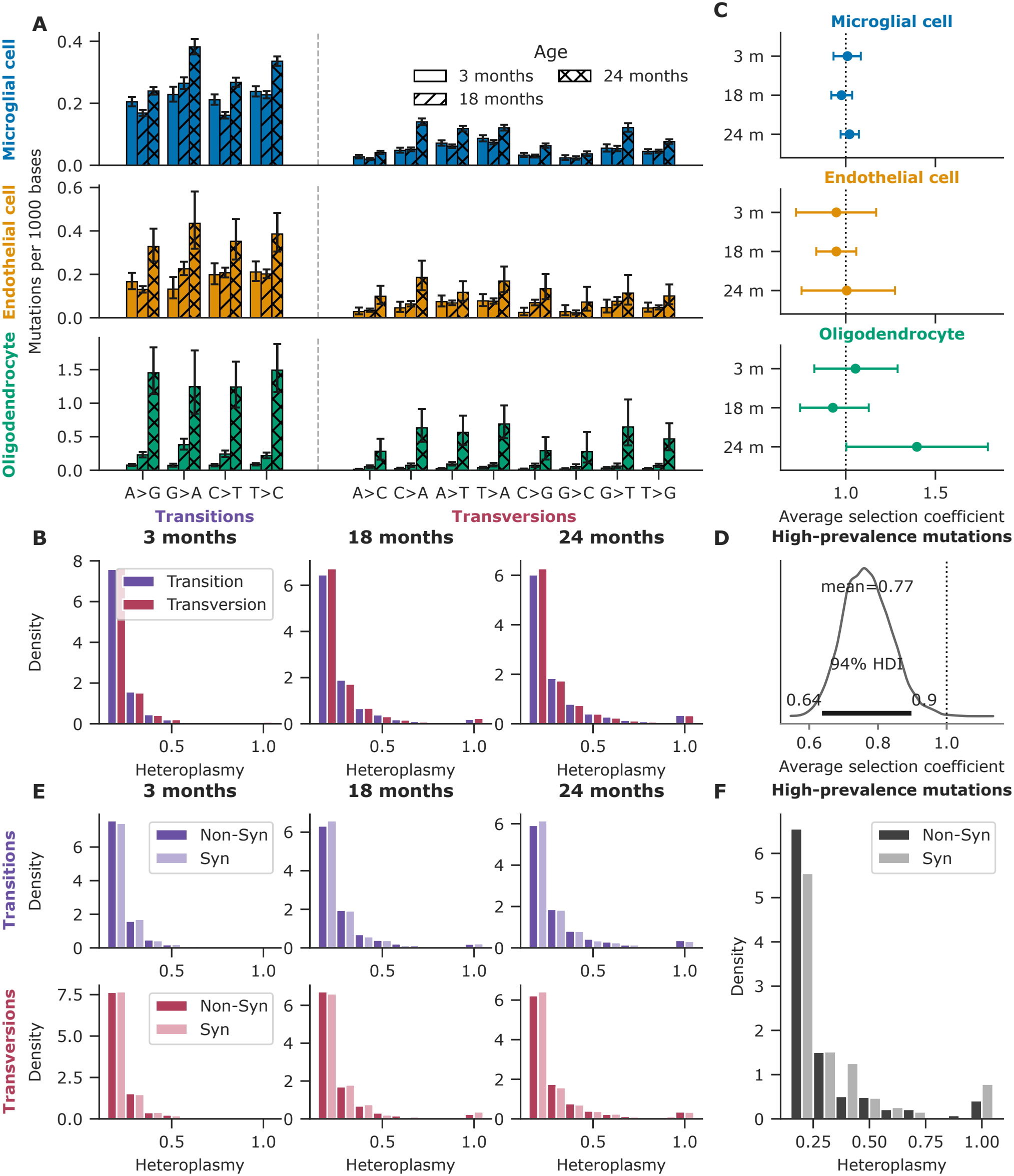
Cryptic mutations accumulate with little evidence of selection, in contrast to high prevalence mutations. A) The mutational spectrum of cryptic mtDNA mutations exceeding 10% heteroplasmy, shown as mutations per 1000 observable bases. Across the three dominant cell types, transition mutations dominate, although all substitution classes increase in number with age. B) Heteroplasmy distributions of transition and transversion mutations are broadly consistent over all ages, indicating comparable expansion dynamics. C) Bayesian modelling of the NS:S ratio after accounting for the bias in mutational spectrum. Across all age groups and cell types, there is limited evidence for selection of cryptic mutations. D) Bayesian modelling of the NS:S ratio of high prevalence (HP, prevalence *>*1%) mutations indicated these mutations are under negative selection on average. E) Heteroplasmy distributions of synonymous and non-synonymous mutations, shown separately for transitions and transversions. No significant differences (p*>*0.05, Mann-Whitney U test) were observed between these distributions for either mutation class across all ages, indicating that coding consequence has no significant influence on heteroplasmy expansion. F) Comparing the heteroplasmy distributions of HP mutations which are non-synonymous or synonymous reveals that the heteroplasmy of NS mutations is significantly lower than S mutations (p=0.01, Mann-Whitney U test).

We then asked whether transitions and transversions expand to higher heteroplasmies at different rates. The marked excess of transitions over transversions 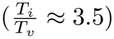 resulted in heteroplasmy distributions which are statistically distinguishable (Mann-Whitney U test FDR adjusted *p* = 1.00, 0.02, 3 × 10^−4^ for ages 3, 18 and 24, respectively); however the magnitude of this difference is negligible. For example, the proportion of mutations with *h >* 0.3 differed only by a maximum of 2 percentage points across all ages (Fig. 2B). This shows that, despite a large difference in mutation frequency, mitochondrial transitions and transversions experience broadly similar expansion dynamics once they are acquired.

Because of the strong bias in the mutational spectrum, we developed a mutation-aware Bayesian model which estimates the substitution-specific mutation probability while accounting for the number of observable synonymous (S) and non-synonymous (NS) mutation opportunities (see Methods 5.4.1). The model estimates an NS:S ratio which describes the average across substitutional classes. We fit the model for each age/cell type combination and found that across all combinations the 94% credible interval of the posterior distribution of the global NS:S ratio encompassed neutrality in all cases (Fig. 2C), providing little evidence for systematic depletion or enrichment of NS mutations after accounting for the strongly biased mutation spectrum. This remained when a richer model allowing substitution-specific selection ratios was fitted to the data (see Supplementary Information S2). In contrast, a model fit to mutations at prevalences *>* 1% (high-prevalence, HP) found that the NS:S ratio indicates negative selection on these more clonal mutations (mean=0.77, 94% credible interval 0.64-0.9, Fig. 2D). This may be due to selective effects on cells as they replicate, which is necessary for mutations to spread to higher prevalences.

We also performed an orthogonal analysis to test whether the overall heteroplasmy distributions of low-prevalence NS and S mutations expand at different rates when separated by transitions and transversions. Within both mutational classes we saw no significant differences in the heteroplasmy distributions of low-prevalence NS and S mutations across all ages (Fig. 2E). This is consistent with the results of the Bayesian model and suggests that NS mutations do not experience purifying selection during their heteroplasmy expansion. We performed the same analysis on mutations at prevalences *>* 1% and found that the heteroplasmy distribution of NS mutations was significantly lower than for S mutations (p=0.01, Mann-Whitney U test, Fig. 2F). Together, these analyses provide little evidence that either purifying or positive selection significantly shapes the accumulation of CLP mutations in the ageing mouse brain, while HP mutations are subjected to negative selection, potentially while cells carrying these mutations replicate and compete. This leaves open the question of whether CLP mutations can have functional consequences in aged tissues.

### 3.3 Somatic mitochondrial mutations are associated with transcriptional alterations in microglia and brain endothelium

Having established that CLP mutations do not experience strong selection, we used the Smart-seq2 Tabula Muris dataset [27] to investigate associations between CLP mutations and transcriptional states in microglia from 18- and 24-month-old mice. We performed differential gene expression (DGE) analysis comparing microglia carrying one or more CLPs at heteroplasmy ≥30% (cases) with microglia in which no CLP was observed (controls). For the purpose of this analysis, the 30% threshold is intended to prioritise variants with potential functional consequences [9, 20, 33]. We matched age and mitochondrial genome coverage distributions between groups, retaining at least 1,630 cells per group. This reduces confounding because these covariates are associated with transcriptional state and the probability of detecting a CLP (Fig. S5; Methods 5.5).

All 196 significantly differentially expressed genes were downregulated in case cells (Fig. 3A), a pattern compatible with previous reports of gene downregulation during ageing [34] and in cells carrying mtDNA mutations [35]. These included genes involved in mitochondrial function (*Vdac3, Dguok* ) [36], proteostasis (*Vcp, Dnaja2, Cct6a*) [37] and lysosomal or endosomal function (*Gusb, Clcn4* ) [38, 39]. We performed functional enrichment analysis of the set of downregulated genes using STRING, focussing on GO biological processes and KEGG pathways. Genes involved in mitochondrial ATP synthesis, oxidative phosphorylation and cellular respiration were over-represented among the downregulated genes, alongside genes involved in endocytic, lysosomal, phagosomal and trafficking processes (Fig. 3B). Genes annotated to metabolic, mitochondrial and neurodegeneration-associated KEGG pathways were also over-represented in the downregulated set (Fig. 3C). Overall, these results associate mitochondrial mutations in microglia with reduced expression of genes involved in respiration and energy metabolism, as well as lysosomal, endocytic and trafficking functions.

**Figure 3:**
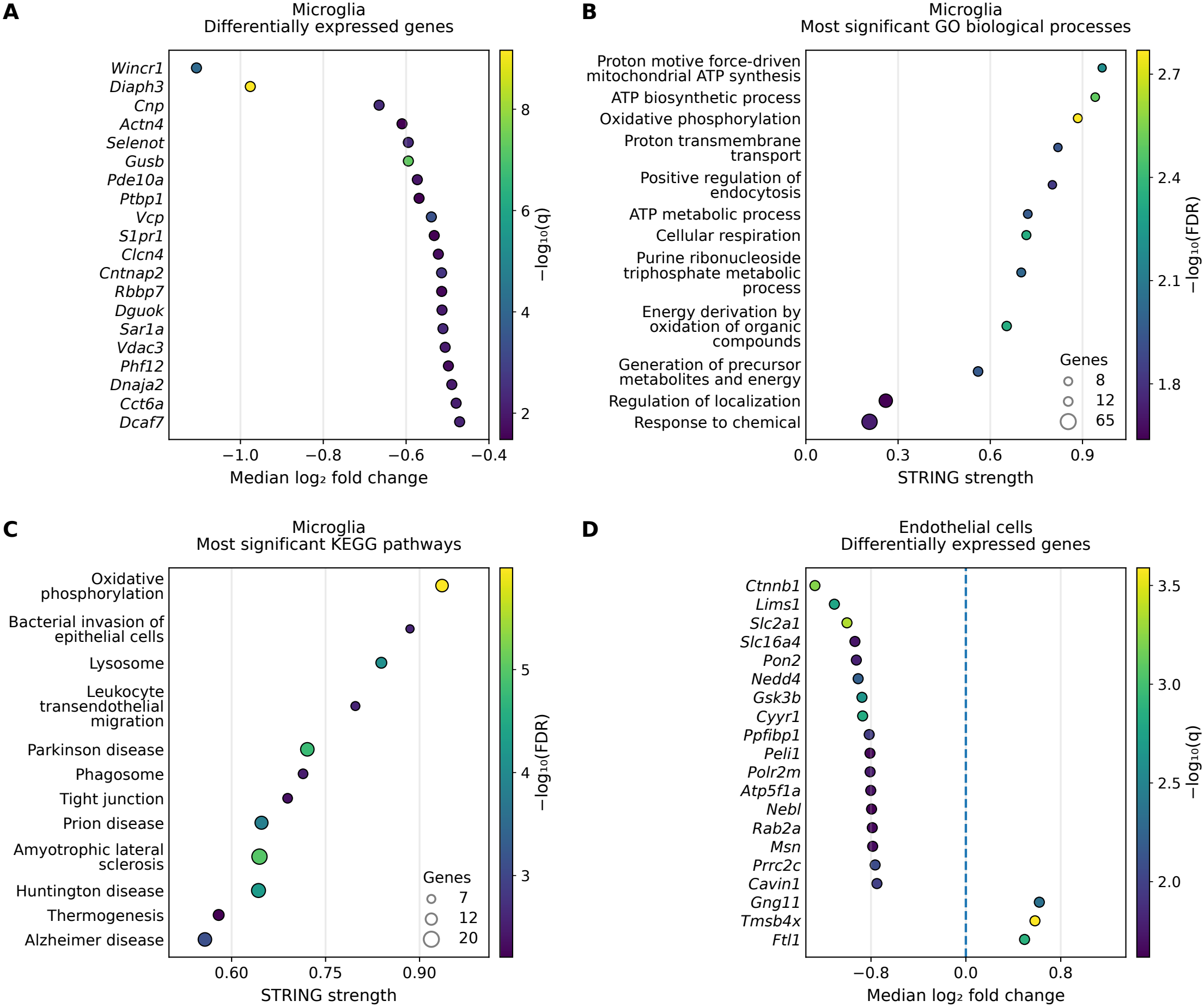
CLP mutations are associated with transcriptional changes in mouse microglia and brain endothelial cells. A) Differentially expressed microglial genes with the largest absolute median log_2_ fold changes in CLP-bearing cells relative to controls (no observed CLP) matched on age and mitochondrial coverage. B) GO biological process enrichment of the downregulated microglial gene set. C) KEGG pathway enrichment of the same gene set. D) Differentially expressed endothelial cell genes with the largest absolute median log_2_ fold changes. Each enrichment panel shows the 12 terms with the lowest FDR (*≤* 0.05), ordered by decreasing STRING strength (log_10_ fold enrichment).

Maintaining brain function during ageing involves cell types with complementary roles, from microglial immune surveillance and clearance to endothelial support of vascular and blood–brain barrier function. We therefore asked whether the association between CLP mutations and transcriptional state also extends to brain endothelial cells. DGE analysis of endothelial cells from the same animals, retaining at least 249 cases and 498 matched controls, identified three upregulated and 20 downregulated genes (Fig. 3D). Among the downregulated genes were *Slc2a1*, encoding the glucose transporter GLUT1, and genes associated with Wnt/*β*-catenin signalling, cytoskeletal organisation and cellular adhesion. The three upregulated genes, *Ftl1, Gng11*, and *Tmsb4x*, have been implicated in iron homeostasis, cellular senescence and actin remodelling, respectively [40, 41, 42, 43]. Although the small gene list did not result in any significantly enriched GO term or KEGG pathway, these transcriptional differences involve genes relevant to endothelial transport, signalling and structural organisation.

### 3.4 Higher heteroplasmy and multiple mitochondrial variants are associated with stronger transcriptional changes in microglia

Because the functional effects of pathogenic mtDNA variants can depend on heteroplasmy [9, 20], we hypothesised that the transcriptional differences associated with CLP carriage would be more extensive in cells with greater intracellular mutational burden. We therefore examined this prediction in microglia, considering both CLP mutation heteroplasmy and the number of mutations per cell. We investigated transcriptional associations with CLP burden by splitting mutation-bearing microglia into lower and upper halves of maximum per-cell heteroplasmy (medians 35% and 59%; Fig. 4A), retaining 1,544 controls and 772 cases per subset. Joint matching ensured comparable distributions of mitochondrial coverage and age composition across the three groups (Supplementary Section S6; Methods Section 5.5).

**Figure 4:**
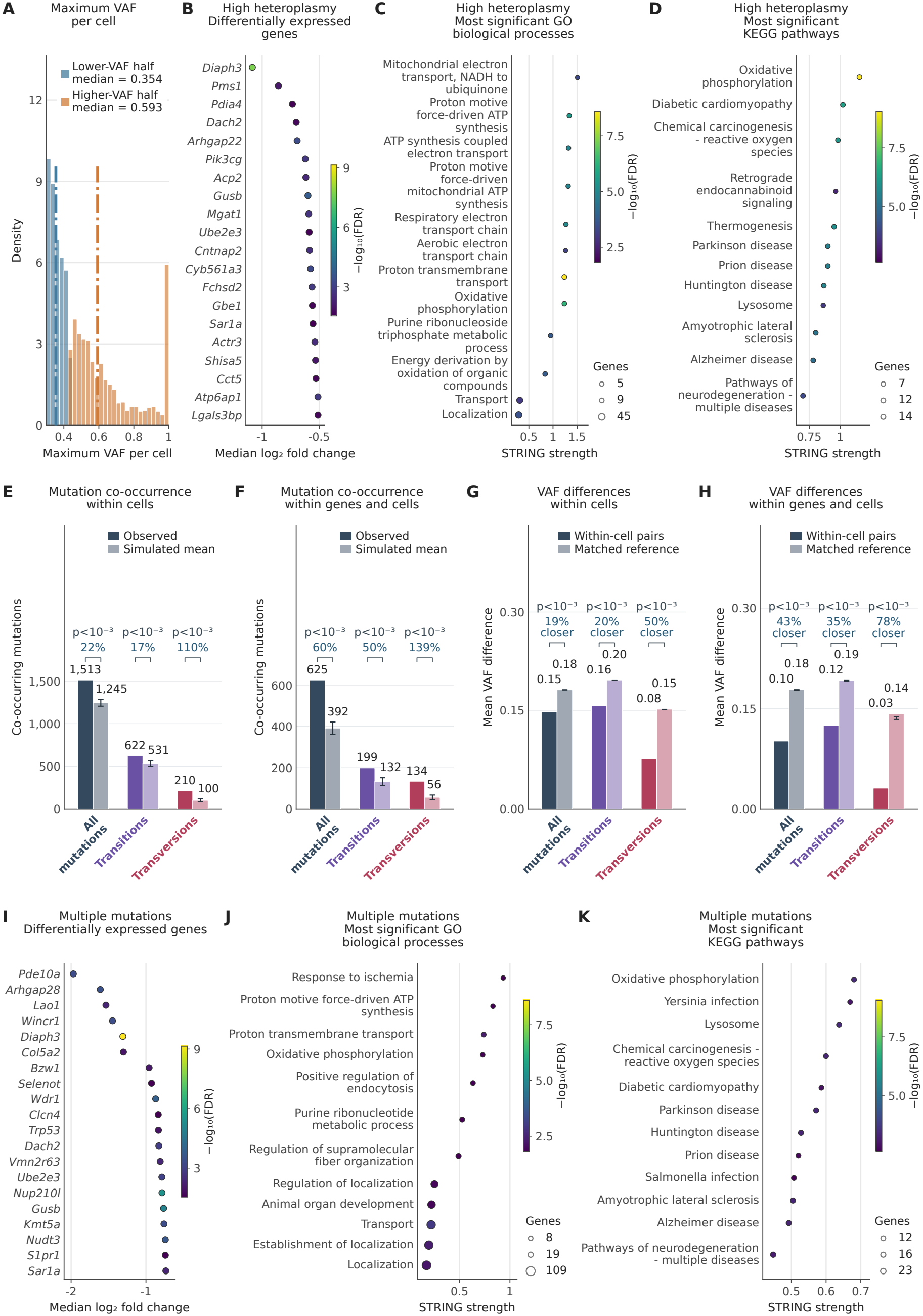
Higher heteroplasmy and multiple mitochondrial mutations are associated with stronger transcriptional changes in aged microglia. Mutations, particularly transversions, tend to co-occur within cells and within genes of the same cell, with similar heteroplasmy. A) Maximum per-cell variant allele frequency (VAF), split into lower and upper halves. B) Differentially expressed genes with the largest absolute median log_2_ fold changes in high-heteroplasmy microglia relative to matched controls. C) GO biological process enrichment for the high-heteroplasmy comparison. D) KEGG pathway enrichment for the high-heteroplasmy comparison. E) Variant co-occurrence counts (variants beyond the first) within cells, compared with Poisson null expectations. F) Variant co-occurrence counts within the same gene and cell, compared with Poisson null expectations. G) Mean absolute VAF differences for within-cell variant pairs versus cross-cell pairs matched by donor and mutation class. Whiskers show central 95% ranges from null simulations for co-occurrence and cross-cell permutations for VAF differences. Percentage labels indicate excess co-occurrence or reduced VAF differences relative to the reference; *p* values are Holm-adjusted across the twelve comparisons. H) Mean absolute VAF differences for variant pairs within the same gene and cell versus cross-cell pairs matched by donor, mutation class, and gene. I) Differentially expressed genes with the largest absolute median log_2_ fold changes in microglia carrying two or more CLPs relative to matched controls. J) GO biological process enrichment for the multiple-CLP comparison. K) KEGG pathway enrichment for the multiple-CLP comparison. Each enrichment panel shows the 12 terms with the lowest FDR (*≤* 0.05), ordered by decreasing STRING strength (log_10_ fold enrichment).

Using the same significance and effect-size thresholds, and with our matched sample sizes in both cases, we identified 86 downregulated genes in high-heteroplasmy cases and eight in low-heteroplasmy cases relative to controls. Statistical enrichment analysis in the high-heteroplasmy group recapitulated the mitochondrial, metabolic and lysosomal processes observed in the full case set (Fig. 4B–D), including the neurodegeneration-related pathways. The GO terms and KEGG pathways had a larger strength compared to those in the full set of mutation-bearing cells, pointing to a stronger and more specific signal for high-heteroplasmy case cells.

Having established that transcriptional differences were more pronounced at higher heteroplasmy, we next investigated whether cells also accumulated multiple CLP mutations. We first asked if multiple variants occurred in the same cell, or within the same mitochondrial gene in a cell, more often than expected by chance. We found that variant co-occurrence exceeded Poisson null expectations by 21.5% within cells and 59.6% within the same gene and cell (both *p <* 10^−3^). This enrichment was greater for transversions (110% and 139%, respectively) than for transitions (17% and 50%, respectively; all *p <* 10^−3^, Fig. 4E, F: Methods 5.6.1). Co-occurring variants also had more similar heteroplasmy than matched cross-cell pairs, with mean variant allele fraction (VAF) differences reduced by 19% within cells and 43% within the same gene and cell (both *p <* 10^−3^). Heteroplasmy similarity was more pronounced for transversions, with mean VAF differences reduced by 50% within cells and 78% within the same gene and cell (both *p <* 10^−3^; Fig. 4G, H; Methods 5.6). These patterns were also consistent in direction across individual donors, although their statistical significance varied (Supplementary Figs. S8–S9).

Having established a non-random co-occurrence of mutations, we next investigated whether cells carrying multiple mutations exhibited more extensive transcriptional changes than cells carrying single mutations. We compared microglia carrying one CLP or multiple CLP mutations with controls (no CLP mutations), retaining 1,155 controls, 577 single-CLP cells and 577 multiple-CLP cells after joint matching. Multiple-variant cells had 271 downregulated and three upregulated genes, whereas single-variant cells had two downregulated genes. Among the top-ranked genes, multiple-variant cases showed larger absolute median fold changes than the full case set (Fig. 4I and Fig. 3A). Statistical enrichment analysis again highlighted mitochondrial metabolism and lysosomal processes, alongside transport, localisation and structural organisation (Fig. 4J). KEGG enrichment recapitulated oxidative phosphorylation, lysosome, phagosome, and neurodegeneration-associated pathways (Fig. 4K). These results support a burden-dependent association, in which higher heteroplasmy or multiple mitochondrial CLPs are associated with a stronger departure from the transcriptional state of cells without observed CLPs.

## 4 Discussion

In this study, we uncover a previously unresolved scale of mitochondrial mosaicism in the ageing brain. We find that cryptic and low-prevalence (CLP, found in *<* 1% of cells) mutations, although at low bulk heteroplasmy in the tissue, can reach high heteroplasmy within the cells that carry them. With age, the brain becomes increasingly mosaic with an appreciable number of cells carrying a mutation near homoplasmy by 24 months in mice. We find evidence that the level of mutation in late life is common across cell types, and further scales with species lifespan. Mutations shared over *>* 1% of cells show evidence of purifying selection, but we find little evidence of such selection among CLP mutations. This suggests that the physiological burden of high-heteroplasmy non-synonymous mutations is not eliminated. Crucially, CLP mutations are associated with altered transcriptional states, in a burden-dependent fashion: more variants in a cell and higher-frequency variants coincide with more pronounced transcriptional shifts. This is compatible with the view, commonplace in other mitochondrial literature, that higher levels of mtDNA mutations cause cellular dysfunction [44].

Nuclear somatic mosaicism has been observed across both neuronal and glial cell types, and been linked to neurodegeneration and reduced cellular resilience [45]. Previous observations of mtDNA deletion accumulation in substantia nigra neurons [46, 47], and bulk duplex sequencing of mouse brain show an age-associated increase in the number of somatic mtDNA mutations [48]. However, bulk measurements leave open an important biological question: do variants accumulate at low heteroplasmy in many cells, or approach homoplasmy in a small number? By resolving intracellular heteroplasmy across brain cell types, we reveal that mouse brain ageing involves not only an increase in mtDNA mutation number, but also many cells carrying near homoplasmic mutations by late life (Fig. 1D-H). While previous bulk studies report age-associated accumulation predominantly among transitions [31, 32], we find that transversions accumulate with age, and exhibit similar heteroplasmy distributions despite their lower abundance (Fig. 2A-B).

Comparative work across species has demonstrated that somatic mutation rates scale inversely with species lifespan, with preliminary evidence that this relationship also extends to mtDNA [29, 28, 24]. In naked mole-rats, for nuclear mutation, efficient excision repair [49], low nuclear mutation burdens [50] and cGAS-mediated enhancement of homologous recombination repair [51] point to enhanced genome maintenance. Consistent with this, we find a substantially lower CLP burden and fewer high-heteroplasmy mutations in age-matched naked mole-rats than mice. A simple extrapolation suggests that naked mole-rats would reach mutational burdens comparable to those of late-life mice when they are also near the end of their considerably longer lifespan [30]. Combined with previous observations in humans and rats [28, 24], these findings suggest that the timescale of accumulation of, physiologically potent, high-heteroplasmy mtDNA mutations is linked to species lifespan.

Our findings suggest that somatic mtDNA mutations experience different selective pressures depending on their prevalence across cells. While CLP mutations, which are predominantly found in only one cell in the sample, show little evidence of selection, widespread mutations exhibit evidence of purifying selection, despite being able to accumulate with age (Fig. 2C-F, Supplementary Fig. S1). Previous bulk duplex sequencing of mouse tissues identified negative selection against non-synonymous mutations at intermediate tissue-level frequencies [48], while analysis of human somatic clones showed that the expansion of truncating mtDNA mutations is strongly suppressed [52]. Experimental work has further demonstrated that engineered non-synonymous *MT-ND4* variants can be purified through reduced cellular fitness, although the direction of selection depends on the metabolic environment [14]. We thus see a clear contrast between negative selection against widespread mutations in large clones and limited evidence of selection in small clones: this yields the hypothesis that CLP mutations might inhibit the expansion of clones that contain them.

Beyond their accumulation, CLP mutations were associated with changes in the transcriptional programmes that support the specialised functions of brain cells. In microglia the differentially regulated genes were over-represented in pathways related to mitochondrial respiration and ATP synthesis, as well as lysosomal, endocytic and phagocytic processes. These pathways are particularly relevant to microglial maintenance of the neuronal environment, where age-related myelin breakdown can burden lysosomal clearance [53]. Endothelial cells also showed distinct transcriptional changes, including reduced expression of *Slc2a1* and genes associated with Wnt/*β*-catenin signalling, cytoskeletal organisation and adhesion, alongside increased expression of stress- and remodelling-associated genes. Similar transcriptional changes have been observed following endothelial-specific disruption of mitochondrial oxidative phosphorylation [54]. These findings suggest that the consequences of mitochondrial mutations in the ageing brain may extend beyond neurons to the microglial and vascular populations responsible for maintaining the neuronal environment.

The association between mitochondrial mosaicism and microglial transcriptional state covaried with intracellular variant burden in a manner consistent with the burden-dependent effects characteristic of mitochondrial disease [9, 55] (Fig. 4). While previous studies have linked specific inherited pathogenic mutations with threshold-like transcriptional reprogramming [20, 56], our findings extend this heteroplasmy-dependent association to the level of the most common form of ageing related mtDNA mutation: those that are cryptic in our samples. CLP mutations co-occurred within cells more frequently than expected by chance, with co-occurring mutations exhibiting more similar heteroplasmy levels than expected suggesting they may be present on the same molecule. Why mutations might be clustered within genes or within the same cells, especially transversions, remains open, pointing to a within-molecule localised burst of mutation. Likewise, cells carrying multiple variants showed more extensive transcriptional changes than those carrying single variants, further supporting a burden-dependent association between mitochondrial variation and nuclear gene expression compatible with the view from mitochondrial disease and culture that high levels of mtDNA mutation cause disease and cellular dysfunction.

A limitation of this study is that we used single-cell RNA sequencing to detect mitochondrial variants and quantify their heteroplasmy, therefore relying on RNA rather than on mitochondrial DNA. However, previous studies have demonstrated substantial concord between RNA-derived and DNA-derived mitochondrial variants, although RNA-specific differences have also been observed [21, 23, 25, 24]. Furthermore, the burden-dependent transcriptional associations cannot establish whether CLP mutations alter cellular state or preferentially accumulate in cells with particular pre-existing states.

This study reveals a previously unrecognised axis of brain ageing: a diverse set of mtDNA mutations accumulating across cell types, with many cells harbouring near-homoplasmic CLP mutations that remain concealed from bulk measurements. The association of these mutations with altered transcriptional programmes in microglia and endothelial cells suggests that their potential significance for brain ageing extends beyond neurons. Establishing how much this pervasive late-life high-heteroplasmy mosaicism has an effect on overall brain ageing, is a key next step.

## 5 Methods

### 5.1 Mice

Animals were housed in a facility according to the UK Home Office guidelines upon approval by the University of Cambridge Animal Welfare and Ethical Review Body and the UK Home Office (project license PP4466737).

### 5.2 Dissociation of adult mouse brains, staining, and sorting

Mouse brains were dissociated using the Adult Brain Dissociation Kit mouse and rat kit (Miltenyi 130-107-677), using a modified protocol [57]. Following debris removal (Miltenyi 130-109-398), cells were fixed in PFA (0.1% final concentration), quenched with glycine, and blocked with staining buffer (Biolegend 420201) and TruStain FcX™ PLUS (Biolegend 156603). After labelling with TotalSeq anti-mouse Hashtags (Biolegend 155831, 155833, 155835), samples were pooled and stained with NeuroFluor NeuO (Stemcell Technologies 01801) before washing and staining with DAPI (D21490) and DRAQ5 (65-0880-92). Single-cell sorting was performed using a BD FACSMelody (BD Bioscience) and live single cells that were highly NeuO positive were sorted into tubes.

### 5.3 Whole-cell sequencing

10x and ONT library preparation was performed at the CRUK Cambridge Institute Genomics Core.

#### 5.3.1 Whole-cell 10x Genomics sequencing

Single cells were processed using the 10x Genomics Chromium GEM-X Universal 3’ Gene Expression (V4) assay (PN 1000779). After library preparation, samples were sequenced on a NovaSeqX (Illumina).

#### 5.3.2 Sequencing of full-length 3’ cDNA transcripts

Single cells were processed using the 10x Genomics Chromium GEM-X Universal 3’ Gene Expression (V4) assay and the mRNA was reverse-transcribed into cDNA. This was then prepared for use in the Ligation Sequencing Kit V14 (SQK-LSK114) and sequenced on a PromethION device (Oxford Nanopore Technologies).

#### 5.3.3 Alignment and read quantification

For 10x Genomics libraries sequenced using Illumina short-read technology, raw reads were aligned to the mouse (GRCm39) or naked mole rat (GCA_944319725.1) reference genome, and gene expression matrices were generated using Cell Ranger (v8.0.1). For 10x Genomics libraries sequenced using Oxford Nanopore Technologies (ONT), reads were processed using SiCeLoRe (v2.1). Smart-seq2 reads were aligned using STAR (v2.7.11b), and gene expression was quantified using HTSeq (v2.0.5).

#### 5.3.4 Variant Calling

Variants were called independently at the cell level, with high-throughput sequencing data being split on cell barcode and each resulting .bam being processed through a previously published custom variant calling pipeline [23], summarised briefly below. All reads aligning uniquely to the mitochondrial genome are kept, reducing the potential contribution of nuclear mitochondrial DNA segments (NUMTs). Reads sharing the same cell barcode, UMI and genomic position were collapsed into a single consensus molecule by majority voting. The most represented base is chosen and ties are broken randomly to avoid reference bias. This majority deduplication reduces the impact of both PCR and sequencing errors.

After deduplication (if applicable), consensus reads are compared to the reference genome and mismatches identified. To calculate heteroplasmy (*h*_*i*_) of a base *i* ∈ [*A, C, G, T* ], we take the ratio of the number of reads assigned to that base (*N*_*i*_) to the total number of reads at that position:

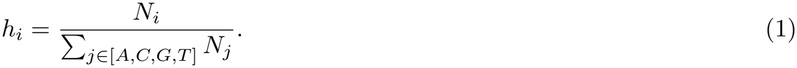

For small insertions and deletions, we define heteroplasmy as the ratio of reads supporting the insertion or deletion to all reads aligning at the start base.

We filter variants in our final dataset based on both depth (*N*_*T*_ =Σ_*j*∈[*A,C,G,T* ]_ *N*_*j*_) and heteroplasmy (*h*_*i*_). For low throughput Smart-seq2 data, the overall mitochondrial read count is higher than in high throughput 10x and ONT, allowing variant calling to lower heteroplasmy without pollution from PCR; we thus keep any mutations with *N*_*T*_ ≥ 200 and *h*_*i*_ ≥ 0.1. For high throughput data with UMI deduplication, we allow variants at sites with 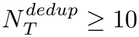 but have a higher threshold on heteroplasmy (*h* ≥ 0.3). The higher heteroplasmy threshold for UMI-based data compensates for the lower post-deduplication depth, requiring at least 3 consensus UMIs to carry a variant before considering it. Cells are excluded from analysis if fewer than 100 mitochondrial sites are covered at sufficient depth.

For each variant, we calculated its prevalence (*p*_*i*_) independently within each donor, defined as the proportion of cells from that donor with sufficient sequencing coverage at the corresponding genomic position in which the variant was detected. Variants with *p*_*i*_ ≤ 0.01 were classified as low-prevalence variants. To ensure that variants observed in a single cell could be classified as low prevalence, we excluded genomic positions with sufficient coverage in fewer than 100 cells from the analysis.

### 5.4 Bayesian Modelling of Selection

#### 5.4.1 Cryptic mutations

To test for differences in the accumulation of non-synonymous and synonymous mitochondrial DNA mutations, we constructed a Bayesian model comparing the probability of observing non-synonymous and synonymous mitochondrial DNA mutations while accounting for differences in baseline mutation rates among nucleotide substitution classes. Analyses were restricted to cryptic single-nucleotide variants. Cells were grouped according to cell type and age, and the model was fitted independently to each group, allowing the relative accumulation of non-synonymous and synonymous substitutions to be estimated separately for each cell type and age. For each mutation, the substitution class was defined by its reference and alternative alleles, for example A*>*G. Mutations and candidate genomic sites were separated into non-synonymous and synonymous groups according to their functional annotation.

To ensure that mutation counts were compared only across adequately observed sites, we first applied a coverage-based filter. For each genomic position and donor, we counted the number of cells with sequencing depth greater than or equal to *d*_min_ = 200. A position was retained for a given donor only when at least *c*_min_ = 100 cells from that donor passed this depth threshold. Coverage values for donor-position combinations that did not satisfy this criterion were masked.

For each cell, indexed *i*, and substitution class, indexed *j*, we then calculated four quantities. We first counted the number of sufficiently covered genomic positions for which a mutation of substitution class *j* would result in a non-synonymous or synonymous mutation, giving 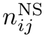 and 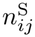 respectively. We then counted the observed cryptic mutations of substitution class *j* producing non-synonymous or synonymous substitutions, giving 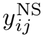 and 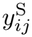. Cells without an observed mutation were retained with a mutation count of zero.

Mutation counts were modelled using Binomial likelihoods,

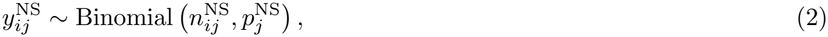

and

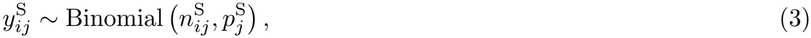

where 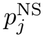 and 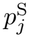 are the probabilities of observing a non-synonymous or synonymous mutation, respectively, at an adequately covered candidate site belonging to substitution class *j*. The Binomial likelihood assumes that candidate sites represent independent Bernoulli trials with a common mutation probability within each substitution class. Consequently, genomic positions are assumed to be independent within cells, and the mutation status of a given position is assumed to be independent across cells. This approximation is expected to be reasonable for cryptic mutations because their low prevalence reduces the contribution of mutations shared through clonal expansion, although the model does not explicitly account for correlations in mutation probabilities between cells from the same donor.

The synonymous mutation probability of each substitution class was assigned an independent Normal prior on the logit scale,

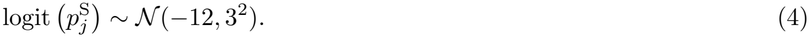

The prior was centred on very small mutation probabilities consistent with the rarity of cryptic mutations while remaining sufficiently diffuse to allow several orders of magnitude of variation.

We parameterised the non-synonymous probability relative to the synonymous probability using a single log-odds ratio shared across substitution classes,

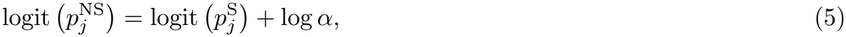

where *α* is the non-synonymous-to-synonymous odds ratio shared across substitution classes within a given age/cell-type combination, with independent estimates obtained for each group. The shared effect was assigned the prior

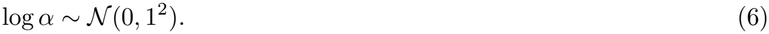

Values of *α <* 1 indicate a depletion of non-synonymous mutations relative to synonymous mutations, while *α >* 1 indicates enrichment. Posterior distributions were estimated using Hamiltonian Monte Carlo as implemented in PyMC. Four independent chains were run with 2,000 tuning iterations and 2,000 retained posterior draws per chain. The target acceptance probability was set to 0.98 and a fixed random seed of 42 was used for reproducibility. Prior predictive samples were generated before posterior sampling to assess the implications of the specified priors.

#### 5.4.2 High-prevalence mutations

In contrast to cryptic mutations, mutations observed in multiple cells may reflect expansion of a single mutational event through a cell lineage rather than independent mutational events. To avoid counting such mutations multiple times, we performed a separate analysis in which the donor, rather than the individual cell, was treated as the observational unit. Each unique mutation was counted only once per donor, irrespective of the number of cells in which it was detected. Mutations were uniquely defined by donor, genomic position, and alternative allele. Because this approach substantially reduced the number of independent mutation observations, high-prevalence mutations were pooled across ages and cell types rather than analysed separately for each group.

The quantities 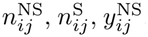, and 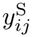 were defined analogously to those in the cryptic mutation analysis, but with *i* indexing donors rather than cells. For each donor and substitution class, the number of candidate sites was calculated by counting each genomic position satisfying the donor-level coverage criterion once, separately for synonymous and non-synonymous substitutions. The corresponding mutation counts represented the number of distinct synonymous and non-synonymous variants observed in that donor. These counts were analysed using the same Binomial likelihoods, priors, and shared-odds parameterisation as described above.

This formulation accounts for the potential non-independence of repeated observations of the same mutation within a donor, although the probability of detecting a mutation at least once within a donor may remain dependent on the number of cells sampled.

### 5.5 Differential gene expression analysis

Here we report the details of the differential gene expression (DGE) analyses between cells harbouring cryptic and low-prevalence (CLP) mitochondrial variants and cells with no observed CLP. Examples of distributional matching are in Supplementary Section S6.

#### 5.5.1 Case definition, matching and analysis

Through our differential gene expression (DGE) analysis, we compared cells containing at least one mitochondrial CLP mutation with heteroplasmy of at least 30% (cases) to cells with no observed CLP (controls). We considered 18- and 24-month-old mice, excluding 3-month-old mice, to avoid comparing very different ages. Low-prevalence mutations are defined as those present in at most 1% of the sample (cells from the same animal), a proxy for somatic mutations; we considered non-synonymous, synonymous and indel mutations, excluding non-coding and intergenic mutations. In control cells, we only allowed for mutations at prevalence *>* 50% to ensure that any mutation present is high prevalence, in spite of possible sampling error in estimating prevalence. We aggregated across donors for statistical power.

After quality control, we normalised counts using cell-specific size factors, excluding from size-factor calculation any gene accounting for more than 5% of total counts in at least one cell [58]. Excluding the highly expressed genes makes normalisation more robust, preventing a few highly expressed genes from strongly influencing all others. Counts for the remaining genes were scaled to sum to 10,000 per cell, with the same scaling factor applied to all genes. Normalisation was followed by the transformation *x* ↦ log(1 + *x*).

We define breadth of coverage – or simply coverage – of a cell as the number of sites of the mitochondrial genome covered at least 200 times, with undeduplicated reads from Smart-Seq2 data from the Tabula Muris Senis dataset [27].

Cells where we observe a CLP are expected to have a higher coverage across the mitochondrial genome; more sites covered means a higher chance of observing a mutation. Since low-prevalence mtDNA mutation levels increase with age, case cells tend to belong to older donors. Age and mitochondrial coverage are, therefore, potential confounders, as they are also expected to be linked with gene expression. Coverage depends on the expression level of the mitochondrially-encoded genes, and gene expression shifts with age. We used distributional covariate matching to reduce confounding by measured age and mitochondrial coverage, subsampling cases and controls to have comparable distributions of age and coverage for the two groups. We used the Python package causalML [59] to perform nearest-neighbour covariate matching on standardised age and mitochondrial genome coverage, subsampling cells to obtain matched case and control groups with comparable covariate distributions.

We repeated the sub-sampling and testing procedure 100 times, selecting caliper values and matching ratio that maximise sample size while ensuring that the absolute standardised mean difference, measured by Cohen’s *d*, is at most 0.1 for both age and coverage. At every run, differential gene expression was assessed using the Python package Scanpy [60], applying a Wilcoxon rank-sum test. We only tested genes detected in at least 1% of cells, or at least 10 cells, whichever is larger, in either the case or control group. Finally, p-values were adjusted using the Benjamini–Hochberg procedure [61].

For each sub-sampled DGE run, we obtained a list of significantly differentially regulated genes after multiple hypothesis correction (*p*_*adj*_ *<* 0.05, Benjamini-Hochberg correction). We identify stably differentially expressed genes as those significant after Benjamini–Hochberg correction in at least 80% of sampling runs, with median absolute log_2_ fold-change at least 0.25 across runs, and use these genes for downstream enrichment analysis. As a negative control, we repeated the DGE analyses after shuffling case/control labels and checked that no gene met the stable differential-expression criteria in any analysis. We report examples of matching for age and coverage in Fig. S5.

#### 5.5.2 Three-way matching for burden-stratified DGE analyses

For the burden-stratified analyses, cases were divided either by maximum per-cell heteroplasmy (or variant allele frequency, VAF) or by the number of CLPs (one versus two or more).

For each three-group analysis, we performed joint nearest-neighbour matching rather than independent pairwise matching. The matching was performed on standardised age and mitochondrial genome coverage, using the same definitions as in the two-group DGE analysis above. We matched the three groups simultaneously using a 2:1:1 ratio (controls, first case subset, second case subset). Thus, the two mutation-bearing subsets were compared against the same controls, while preserving comparable age and mitochondrial coverage distributions across all three groups. We report an example of this in Figs. S7 and S6. Within each matched set, each case subset was compared with the shared control group using the same expression filtering, significance, fold-change and stability criteria (Section 5.5.1).

#### 5.5.3 Gene Ontology and KEGG pathways analysis

We perform functional enrichment analysis to statistically interpret the biological processes and pathways over-represented among significant DGE genes using the STRING database API. For each comparison, the foreground comprises the stably differentially expressed genes, and the background comprises genes tested in at least 80% of matching runs, with the per-run detection filter defined above. GO Biological Process terms and KEGG pathways are selected among those with false-discovery rate ≤ 0.05; the 12 most significant terms per panel are displayed in descending STRING strength, log_10_(observed*/*expected). Enrichment results are reported in Fig. 4C–D and J–K.

### 5.6 Mitochondrial variant co-occurrence and VAF similarity, Fig. 4E–H

We considered microglia from 18- and 24-month-old donors, for all variants passing the thresholds (prevalence ≤ 1%, heteroplasmy ≥ 30%), and separately for transition SNPs and transversion SNPs. The all-variant set also includes indels and non-coding variants. Gene-wise analyses used the 13 protein-coding and the two ribosomal RNA genes.

Main-text Fig. 4E–H presents pooled results, obtained by combining statistics and null draws from donor-level models. Supplementary Figs. S8 and S9 report the corresponding donor-wise results.

#### 5.6.1 Co-occurrence counts, Fig. 4E, F

Let *K*_*di*_ be the number of variants in cell *i* of donor *d, X*_*dig*_ the number of variants in gene *g*, and (*x*)_+_ = max(*x*, 0). We counted additional variants beyond the first in each cell or cell–gene combination, defining the two co-occurrence statistics:

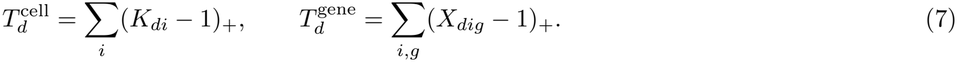

**Table 1:** Illustrative contributions of variant-call patterns to the co-occurrence statistics of Eq. 7. Each letter represents one distinct qualifying variant call, with the letter identifying its gene: repeated letters denote different calls in the same gene. *A, B* and *C* are different selected genes. Same donor is always assumed.

| Variant calls in one cell | Contribution to *T*<sub>*d*</sub><sup>cell</sup> | Contribution to *T*<sub>*d*</sub><sup>gene</sup> |
|---|---|---|
| None | 0 | 0 |
| *A* | 0 | 0 |
| *A*, *A* | 1 | 1 |
| *A*, *B* | 1 | 0 |
| *A*, *A*, *A* | 2 | 2 |
| *A*, *A*, *B* | 2 | 1 |
| *A*, *B*, *C* | 2 | 0 |
| *A*, *A*, *B*, *B* | 3 | 2 |

##### Co-occurrence within cells (Fig. 4E)

We tested whether variants co-occurred within cells more or less often than predicted by the cell-only null model. The test statistic was the total co-occurrence count, obtained by summing *T*_*d*_^cell^ across all cells of all donors.

To obtain its null distribution, we simulated variant assignments separately for each donor. We fixed each donor’s total number of variants *N*_*d*_ =Σ _*i*_ *K*_*di*_ across its *n*_*d*_ eligible cells and independently reallocated variants among all that donor’s eligible cells, proportional to the empirical mitochondrial breadth of coverage *L*_*di*_ (the number of mitochondrial genome sites with depth at least 200 for cell *i* of donor *d*):

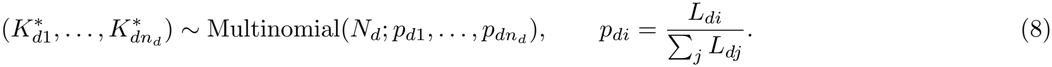

*L*_*di*_ was kept fixed at the values observed. For each simulated dataset, we recalculated the co-occurrence count for each donor and summed these counts across donors. Repeating this procedure 100,000 times produced the distribution of pooled counts predicted by the null model. We compared the pooled observed count with this simulated distribution using a two-sided plus-one Monte Carlo *p* value, which is standard for simulation-based tests, essentially counting how many simulated datasets give a statistic that is at least as extreme as the observed empirical value.

Fig. 4E shows the pooled observed count alongside the expected count under the null model, estimated as the mean of the pooled simulated counts. Percentage labels express the observed count excess relative to this simulated mean. Whiskers show the 2.5th and 97.5th percentiles of the pooled simulated counts, indicating a central 95% null range.

##### Co-occurrence within the same cell and gene (Fig. 4F)

For within-gene-and-cell co-occurrence, let *C*_*dig*_ be callable breadth of coverage in gene *g* and fix each cell’s total number of variants in the selected gene regions *M*_*di*_ = Σ_*g*_ *X*_*dig*_, to the value observed empirically. We estimated one variant rate per gene within each donor and variant set assuming a null Poisson model:

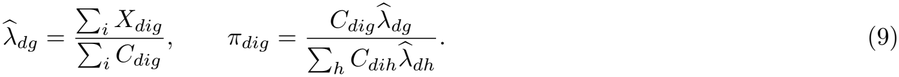

We underline that these gene-wise fitted rates were estimated separately for each donor, so that the animal keeps being the biological unit. We simulated independently across cells: for each cell keep its total number of variant calls fixed, randomly allocate those variants among the genes using the fitted probabilities, and record the resulting count in each gene. Formally:

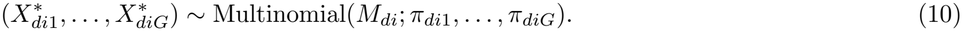

Let 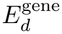 denote the expected total within-gene-and-cell co-occurrence count for donor *d*, corresponding to 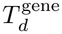 in Eq. 7. We calculated this expectation analytically for use in the gene test. To do that, consider allocating *n* variant calls among categories, with probability *p* of allocating each call to a particular category. The number of calls *Y* in that category follows a binomial distribution, *Y* ∼ Binomial(*n, p*), with mean *np*.

The contribution to the co-occurrence statistic is (*Y* − 1)_+_: zero when the category contains no calls, and otherwise its call count minus one. To calculate its expectation, we subtract the probability of at least one call from the expected call count. Since the probability of no calls is (1 − *p*)^*n*^,

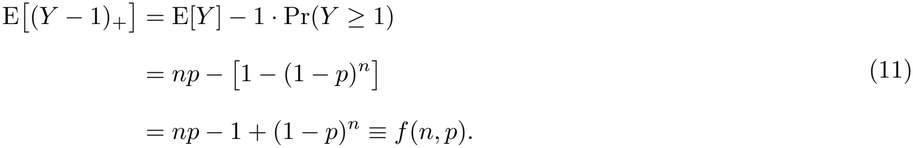

For within-gene-and-cell co-occurrence, the categories are genes within each cell, so we use *n* = *M*_*di*_ and *p* = *π*_*dig*_ and sum over cell–gene combinations. Therefore, for each donor *d* the null mean is

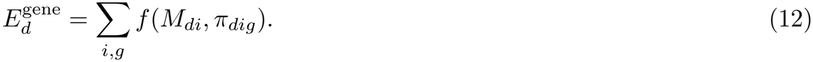

The observed gene test statistic was the raw co-occurrence count minus its fitted null expectation:

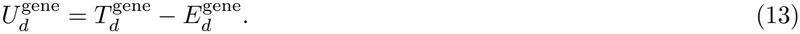

This measures the excess or deficit of within-gene co-occurrence relative to what the fitted gene model predicts. After generating each simulated dataset, we refitted the gene rates separately within each donor and variant set. Using these refitted rates, the fixed callable coverage and the fixed cell totals, we analytically recalculated that dataset’s null expectation and obtained its test statistic:

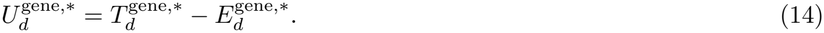

This procedure is a parametric bootstrap with gene rates refitted for every simulated dataset.

We pooled the observed and independently simulated donor contributions:

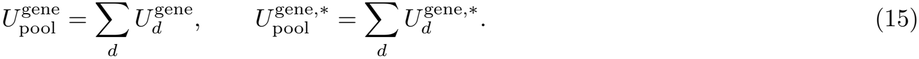

We compared the observed pooled gene statistic with 100,000 simulated pooled gene statistics, again using a two-sided plus-one Monte Carlo *p* value.

Fig. 4F shows the total observed gene co-occurrence count alongside the mean of the simulated raw total counts. Percentage labels express count excess relative to this simulated mean. Whiskers give the 2.5th and 97.5th percentiles of the simulated raw total counts, indicating central 95% null ranges. Fig. S8 reports the donor-wise results, obtained as above but without averaging across donors.

#### 5.6.2 VAF similarity, Fig. 4G, H

We measured VAF similarity using the absolute difference of heteroplasmies |*h*_*u*_−*h*_*v*_| of two variant calls, where heteroplasmies were expressed as fractions between zero and one. Smaller differences indicate more similar VAFs.

##### VAF similarity within cells (Fig. 4G)

We tested whether variants occurring in the same cell had more or less similar VAFs than variants occurring in different cells of the same donor. We formed all unordered pairs of qualifying variant calls within each cell, counting each pair once.

For each within-cell pair VAF difference, we calculated a matched reference value: the mean absolute VAF difference over all eligible pairs whose two calls came from different cells of the same donor. Reference pairs matched the within-cell pair’s combination of single-nucleotide and indel call types; for example, if a within-cell pair was made up of a transition and an indel, we used all possible cross-cell pairs of a transition and an indel.

For each cell, we averaged the VAF differences of its within-cell pairs. We then averaged these cell means equally within each donor, obtaining the donor-level within-cell mean 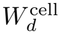. Applying the same averaging procedure to the corresponding matched reference values gave 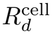.

The donor-level test statistic was the difference between the matched reference mean and the within-cell mean:

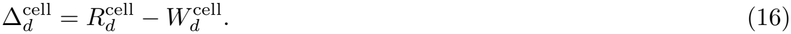

Positive values indicate more similar VAFs within cells; negative values indicate less similar VAFs.

To obtain the null distribution of the test statistic, we randomly shuffled VAF values among qualifying calls separately within each donor and call type, keeping single-nucleotide calls and indels separate. After each shuffle, we recalculated both 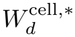 and 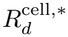 and obtained the permuted statistic 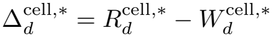.

We pooled the observed and permuted statistics across donors:

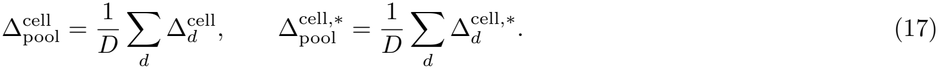

*D* is the number of donors.

Repeating the shuffling procedure 100,000 times produced the null distribution of the pooled statistic. We compared the observed statistic with this distribution using a two-sided plus-one Monte Carlo *p* value.

Fig. 4G shows the donor-averaged within-cell mean alongside the donor-averaged matched reference mean. Both bar heights were calculated from the observed VAFs. Percentage labels express the reduction in the within-cell mean relative to the matched reference mean. Whiskers show the 2.5th and 97.5th percentiles of the donor-averaged reference means recalculated after shuffling, giving a central 95% null range for the reference statistic.

##### VAF similarity within the same cell and gene (Fig. 4H)

For this analysis, we retained variants assigned to the 13 protein-coding genes and the two ribosomal RNA genes. We then considered the pairs of within-cell variants that belonged to the same gene. Each pair was matched to all eligible cross-cell call pairs from the same donor, requiring the same gene and the same combination of single-nucleotide and indel call types.

We calculated the within-cell mean 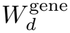 and matched reference mean 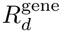 using the same averaging procedure as above: first averaging across all retained same-gene pairs within each cell, then averaging cells equally within each donor.

The donor-level test statistic was

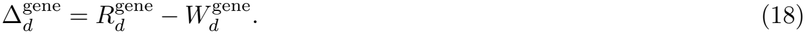

Positive values indicate more similar VAFs among variants occurring in the same cell and gene.

To obtain the null distribution, we shuffled VAF values separately within each donor, gene and variant type. After each shuffle, we recalculated both means and their difference:

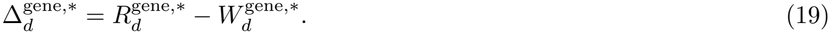

We averaged the observed donor statistics and, for each permutation, the independently permuted donor statistics. We compared the pooled observed statistic with 100,000 pooled permuted statistics calculating a two-sided plus-one Monte Carlo *p* value.

Fig. 4H shows the donor-averaged within-cell-and-gene mean alongside its donor-averaged matched reference mean, both calculated from the observed VAFs. Percentage labels express the reduction relative to the matched reference mean. Whiskers show the 2.5th and 97.5th percentiles of the donor-averaged reference means recalculated after shuffling. Fig. S9 reports the corresponding donor-wise results, obtained as above but without the averaging across donors.

##### Multiple-testing correction

Holm correction was applied jointly across all twelve pooled tests: the two co-occurrence count analyses and the two VAF similarity analyses in Fig. 4E–H, each evaluated separately for all qualifying variants, transition SNPs and transversion SNPs.

## Data Availability

The Tabula Muris Senis raw dataset is available on AWS at https://registry.opendata.aws/tabula-muris-senis/. The Allen Brain Cell Atlas raw dataset is available from the NCBI Gene Expression Omnibus under accession GSE246717. The newly generated 10x Genomics Chromium and Oxford Nanopore Technologies scRNA-seq data are currently being deposited in a public repository. Accession details will be provided once deposition is complete.

## Code Availability

The scMitoCrypt pipeline used for our novel data, code for further analysis and to generate figures will be accessible via GitHub at publication.

## Acknowledgement

Cell sorting/flow cytometry analysis for this project was done by R. Schulte and G. Grondys-Kotarba from the Cambridge Institute for Medical Research Flow Cytometry Facility for cell sorting. We thank the CRUK Cambridge Institute Genomics Core Facility for library preparation and 10X Genomics multiome and sequencing services. We thank Zhiguang Zheng for mouse work, Hetvi Jethwani and Kamal Sukandar for discussions on the manuscript.

## Supplementary Information

### S1 Results of analysis on higher prevalence mutations

**Figure S1:**
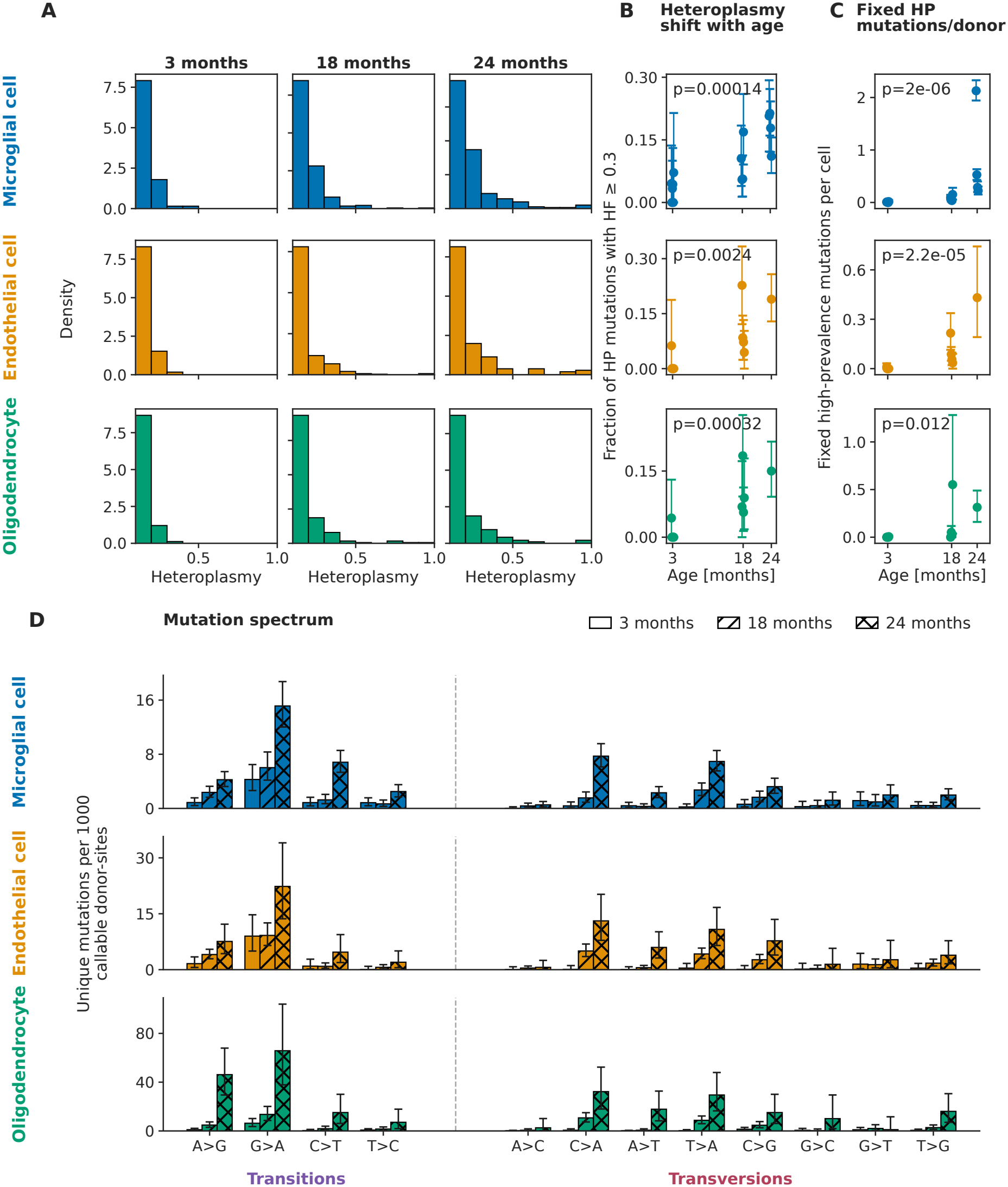
High-prevalence (*>* 1% prevalence) mutations are seen to accumulate along with low-prevalence mutations, but are subject to selective effects as seen in Fig. 2. A) The heteroplasmy distribution of high-prevalence mutations shifts with age, though less markedly than that of low-prevalence mutations. Shown is the median cellular heteroplasmy of every mutation, with counts normalised by number of unique mutations. B) The proportion of HP mutations with a median heteroplasmy above 30% increases with age (p-values shown are Spearman R correlation). C) The number of fixed HP mutations per cell also increases with age across cell types. These absolute counts may be inflated by inherited mutations present in all cells at low heteroplasmies that have had heteroplasmy expansion across many cells, rather than somatic mutational events spreading throughout the tissue. (p-values shown are Spearman R correlation). D) The mutational spectrum of high prevalence mutations does not show the same strong enrichment for transitions over transversions, though transitions do still predominate.

### S2 Hierarchical Bayesian Modelling of Selection

In addition to the shared-effect Bayesian model described in Methods, we fitted a hierarchical model in which the non-synonymous-to-synonymous odds ratio was allowed to vary between substitution classes. Class-specific odds ratios were drawn from a shared hierarchical distribution, allowing information to be partially pooled across substitution classes while retaining an estimate of the population-level effect. All quantities were defined as in Methods 5.4.1, such that for every cell *i* and mutant class *j*:

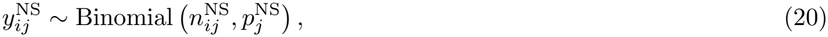

and

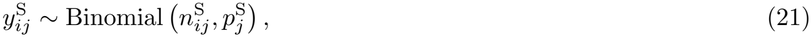

where 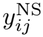, 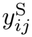 are the number of observed non-synonymous and synonymous mutations, 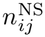 and 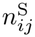 are the number of sufficiently covered genomic positions for which a mutation of substitution class *j* would result in a non-synonymous or synonymous mutation, and 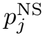 and 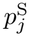 are the probabilities of observing a non-synonymous or synonymous mutation, respectively, at an adequately covered candidate site belonging to substitution class *j*.

As in the shared-effect model, the synonymous mutation probability for each substitution class was assigned an independent Normal prior on the logit scale, ensuring that the corresponding probability remained within the interval (0, 1).

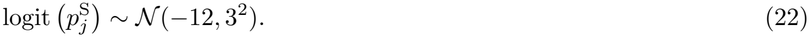

To allow partial pooling of information across substitution classes, we assigned the class-specific log odds ratios a hierarchical prior using a non-centred parameterisation,

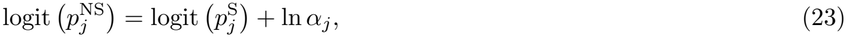

where *α*_*j*_ represents the non-synonymous-to-synonymous odds ratio for substitution class *j*.

We then introduce a hierarchy to partially pool information across substitution classes. The log odds ratios were assigned a hierarchical non-centred prior,

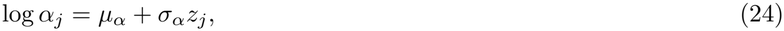

with

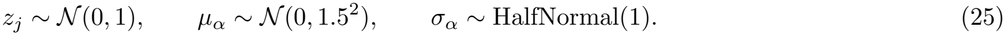

In this model, *µ*_*α*_ represents the median odds ratio of the inferred population distribution of substitution classes. Unlike the shared-effect model, this quantity describes the central tendency across substitution classes rather than an effect weighted by their relative mutation frequencies. *σ*_*α*_ then describes how much individual substitution classes differ from the population-level effect. Thus, larger *σ*_*α*_ implies more heterogeneity between classes. *z*_*j*_ describes where substitution class *j* lies in the population distribution with a value of ±1 meaning a deviation of 1 standard deviation above or below the population mean. This hierarchical structure allows estimates for substitution classes with relatively few observations to be informed by the overall distribution of effects, while allowing substitution classes with abundant observations to deviate from the group mean. Posterior distributions were estimated using Hamiltonian Monte Carlo as implemented in PyMC. Four independent chains were run with 2,000 tuning iterations and 2,000 retained posterior draws per chain. The target acceptance probability was set to 0.98, and a fixed random seed of 42 was used for reproducibility. Posterior means and 95% credible intervals were used to summarise parameter estimates.

**Figure S2:**
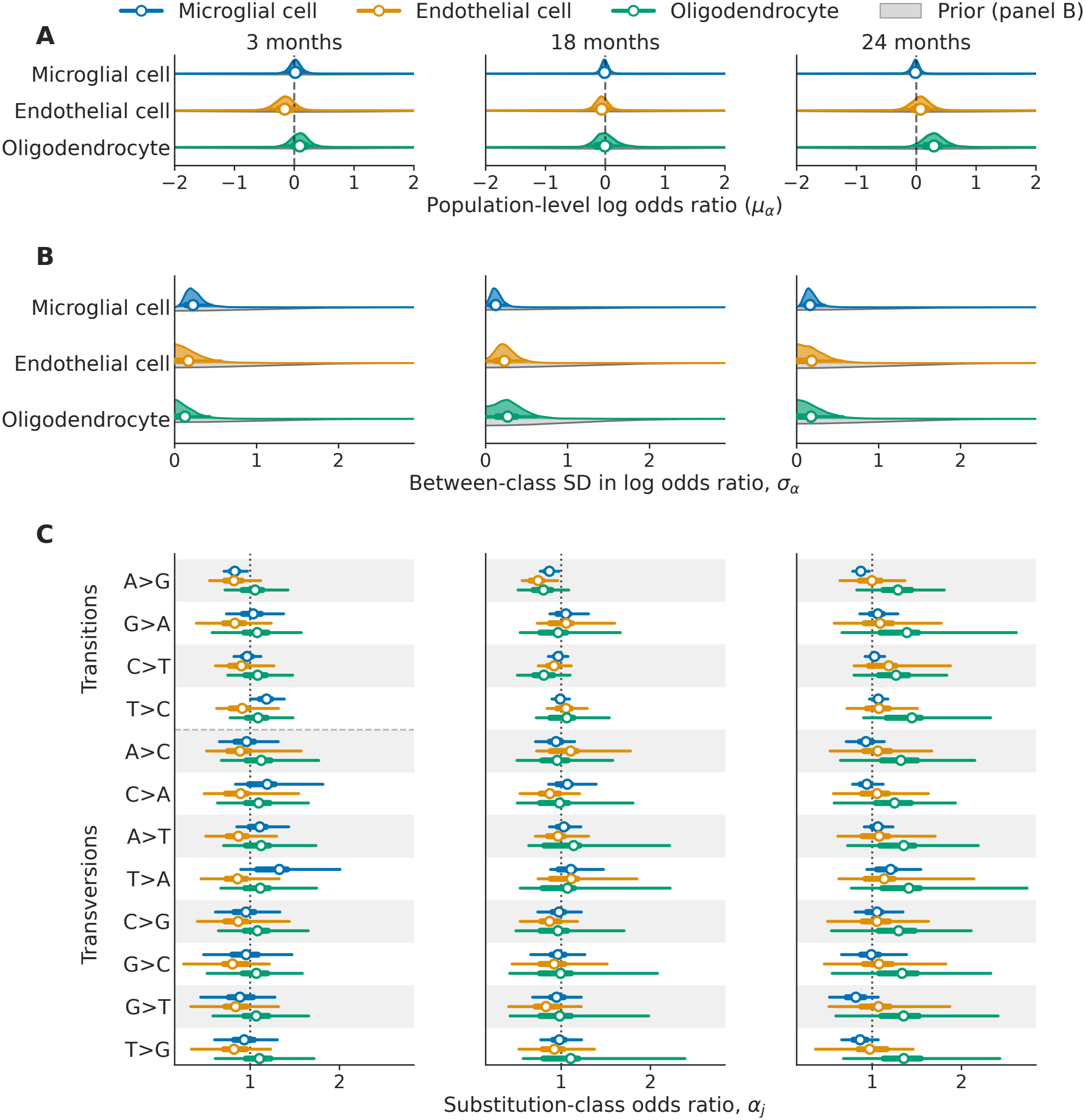
A richer Bayesian model finds no more evidence of selection than the shared odds model. A) The population log-odds ratio does not show strong deviation from neutrality in all cell-type/age combinations. B) The between-class standard deviation stays relatively small for all cell-type/age combinations, but does not support no deviation in microglial cells. This indicates some variation in the selective pressures on various mutation classes, though it is small. C) The substitution-specific selection coefficients all encompass support for neutrality, with some variation around this point. None have strong evidence for strong purifying or positive selection. All box plots show posterior median as white point, 50% credible interval as thick box, and 95% credible interval as thin whisker.

### S3 Robustness of the site-frequency spectrum comparison to cell-type composition

In Fig. 1G the site-frequency spectra (SFS) of 13- and 24-month-old mice were compared after pooling all eligible cells within each age group. Because the relative abundance of different cell types varied between the age groups, we performed a composition-matched resampling analysis to corroborate the results, verifying they were not driven by the difference in cell type proportions.

**Figure S3:**
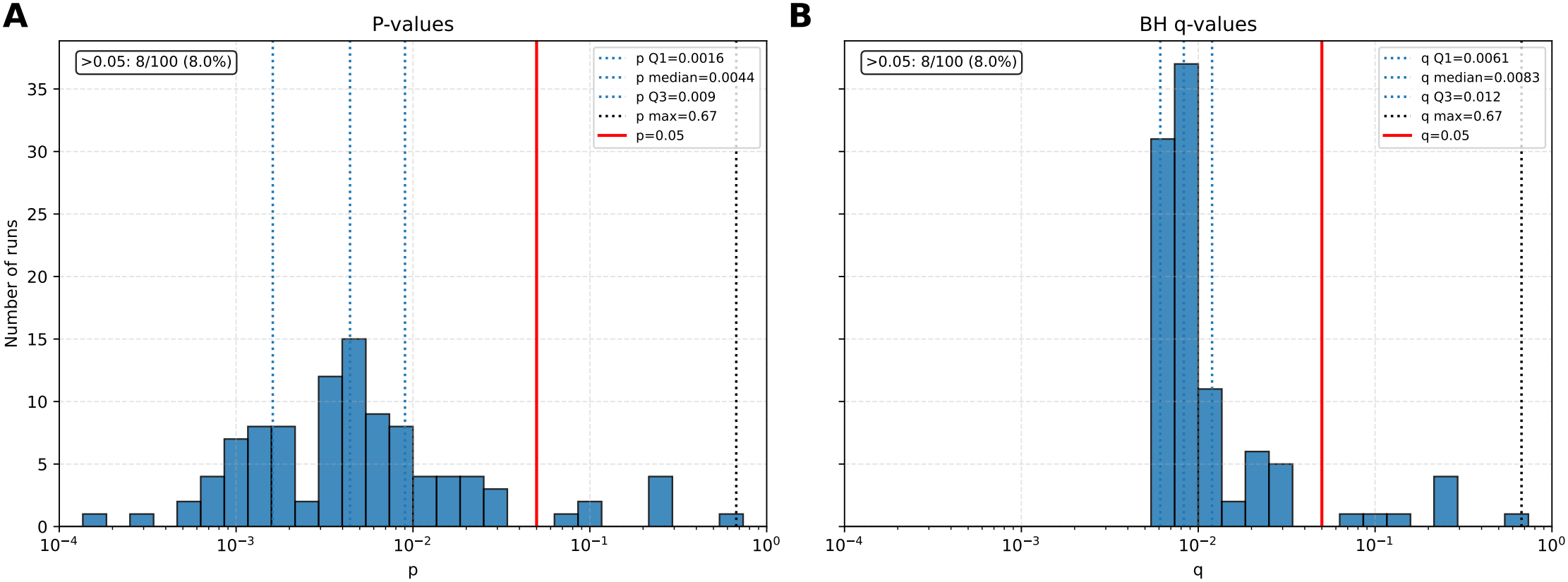
Composition-matched comparison of the site-frequency spectra of 13- and 24-month-old mice. Distributions of the nominal *p*-values (**A**) and Benjamini–Hochberg-adjusted *q*-values (**B**) obtained from 100 independent resampling runs matched for cell-type composition. In each run, the heteroplasmy distributions were compared using a two-sided Mann–Whitney *U* test. Blue dotted lines denote the first quartile, median and third quartile; x-axes are logarithmic; black dotted lines denote the maximum value; red lines indicate the significance threshold of 0.05. In both panels, 92 of the 100 runs fell below this threshold.

The two 24-month datasets were pooled and compared with the 13-month dataset. Only the nine cell types represented in both age groups were included. In each of 100 independently seeded resampling runs, cells were sampled without replacement within each cell type. The numbers sampled were chosen to maximise the use of available cells while maintaining nearly identical cell-type proportions between age groups. The overall ratio of 24- to 13-month cells was fixed to the ratio in the available data (11,152*/*1,730 = 6.45). Consequently, each run contained 6,240 cells from 24-month-old mice and 968 cells from 13-month-old mice, with the abundance of each cell type differing between groups by at most 0.01 percentage points.

For each resampled dataset, variants were selected from the sampled cells and filtered using the same criteria as in the main analysis: heteroplasmy ≥ 0.3, read depth ≥ 10, at least 100 cells with sufficient coverage at the position, and mutant-sequenced proportion ≤ 0.01. The resulting unbinned heteroplasmy values were compared between age groups using a two-sided Mann–Whitney *U* test. Benjamini–Hochberg-adjusted *q*-values were also calculated across the 100 resampling runs.

All 100 runs produced a positive rank-biserial correlation, consistently indicating higher heteroplasmy values in the 24-month group. The distributions of the resulting *p*- and *q*-values are shown in Fig. S3. Both distributions were concentrated well below 0.05: the median *p*-value was 0.0044 (interquartile range: 0.0016–0.0090), and the median adjusted *q*-value was 0.0083 (interquartile range: 0.0061–0.012). The difference remained significant at *q <* 0.05 in 92 of the 100 runs, while eight runs produced *p*- and *q*-values above 0.05. These resampling experiments therefore support the main-text result and rule out the possibility that the observed difference in the SFS is driven solely by differences in cell-type composition between the age groups.

### S4 Cell-type resolved comparisons of heteroplasmy distributions

In Fig. 1H we compared the quartiles of the heteroplasmy distribution of LP variants in the brains of 2-month-old and 24-month-old mice, considering all cell types, showing that the 24-month-old distribution is shifted towards higher heteroplasmy values. In Supplementary Fig. S4A we show the same trend in the heteroplasmy distributions in all cells.

The 2-month-old mice dataset (from Ref. [26]) is enriched in neurons, while the 24-month-old cells (from our animals) have very few neurons. In Supplementary Fig. S4B we compare the heteroplasmy distributions of all cells excluding neurons, still observing a pronounced and highly significant shift. This verifies that the heteroplasmy shift is not driven by the 2-month-old neurons.

In Supplementary Fig. S4C, D we restrict the analyses to microglia and endothelial cells, showing again a significant age-related shift in the heteroplasmy distributions.

In other cell types, either or both datasets have a very small number of variants, which reduces statistical power, as shown in Table S1.

Together, these additional analyses show that the heteroplasmy distribution shift between the overall mitochondrial LP variants in 2-month-old and 24-month-old, reported in Fig. 1H, is not driven by differences in cell-type composition.

**Table S1:** Number of cells and CLP variants by cell type in the 10x Chromium datasets.

|  | 24mo mice |  | 2mo mice |  |
| Cell type | Cells | CLPs | Cells | CLPs |
|---|---|---|---|---|
| Neurons | 16 | 0 | 2957911 | 507 |
| Microglia | 2952 | 32 | 86232 | 18 |
| T cells | 2257 | 8 | 0 | 0 |
| Astrocytes | 2172 | 1 | 302503 | 79 |
| Endothelial | 1543 | 10 | 88011 | 38 |
| Pericytes | 779 | 2 | 24907 | 3 |
| Ependymal | 736 | 2 | 4807 | 3 |
| B cells | 502 | 4 | 0 | 0 |
| Oligodendrocytes | 389 | 3 | 422574 | 373 |
| Macrophages | 315 | 2 | 5626 | 0 |
| OPCs | 112 | 1 | 122605 | 59 |
| **Total** | **11773** | **65** | **4015176** | **1080** |

### S5 Number of variants by cell type in Figs. 1G, I - Oxford Nanopore

In Fig. 1G we compared the site-frequency spectra (SFS) of 13- and 24-month-old mice pooling cell types within each age group. In SI.S3 we performed comparisons after matching cell-type composition. In Table S2 below, first two columns, for each cell type we report the counts of cells and mitochondrial LP variants for the 24-month-old and 13-month-old ONT dataset.

In Fig. 1I we compare LP variants in microglial cells from 24-month-old mice and age-matched naked mole rats (NMR), showing that heteroplasmy is significantly lower in the NMR dataset. In the third column of Table S2 we report cell and mitochondrial CLP variant counts for the ONT 24-month-old naked mole rat (NMR) dataset. We see that, apart from microglia, other cell types are scarce and have at most 2 mitochondrial variants. For this reason, we do not compare heteroplasmy distributions for other cell types.

**Figure S4:**
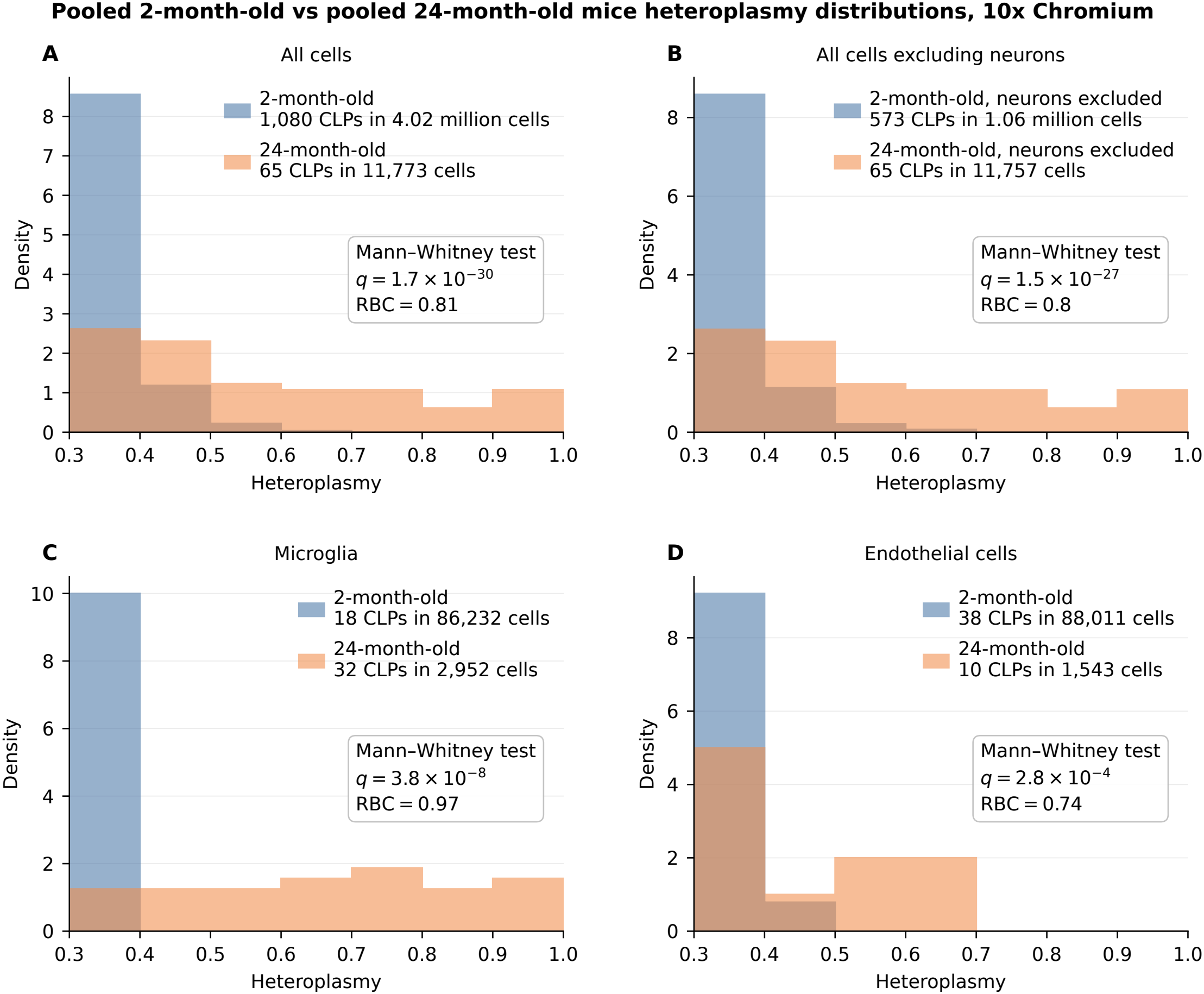
The age-associated shift towards higher heteroplasmy observed in the 10x Chromium dataset is not driven by differences in cell-type composition. A) Across all pooled cells and cell types, the heteroplasmy distribution is shifted towards higher values in 24-month-old mice compared with 2-month-old mice. B) The shift persists after excluding neurons, which are enriched in the 2-month-old dataset and scarce in the 24-month-old dataset. C) Microglial cells show a significant shift towards higher heteroplasmy with increasing age. D) Endothelial cells show the same pattern. Other cell types are scarce or have very few variants. Mann–Whitney test results and rank-biserial correlations (RBC) are shown in each panel. Reported *q* values were obtained using Benjamini–Hochberg correction for multiple testing.

**Table S2:** Number of cells and CLP variants by cell type in our Oxford Nanopore datasets.

|  | **24mo mice** |  | **13mo mice** |  | **24mo NMR** |  |
| **Cell type** | **Cells** | **CLPs** | **Cells** | **CLPs** | **Cells** | **CLPs** |
|---|---|---|---|---|---|---|
| Microglia | 3217 | 245 | 213 | 4 | 2383 | 30 |
| Astrocytes | 2483 | 22 | 736 | 4 | 846 | 2 |
| Tcell | 1644 | 39 | 69 | 2 | 0 | 0 |
| Endothelial | 1585 | 65 | 143 | 3 | 106 | 2 |
| Ependymal | 617 | 7 | 19 | 1 | 0 | 0 |
| Pericytes | 543 | 9 | 51 | 2 | 0 | 0 |
| Bcell | 482 | 14 | 0 | 0 | 0 | 0 |
| Macrophages | 314 | 16 | 99 | 5 | 85 | 2 |
| Oligodendrocytes | 205 | 19 | 292 | 6 | 0 | 0 |
| Neurons | 62 | 0 | 81 | 7 | 0 | 0 |
| OPCs | 0 | 0 | 27 | 0 | 0 | 0 |
| **Total** | **11152** | **436** | **1730** | **34** | **3420** | **36** |

### S6 Supplementary information on differential expression and mitochondrial variant co-occurrence

Here we report examples of age and mitochondrial-coverage matching (Figs. S5, S6 and S7; Methods Section 5.5).

**Figure S5:**
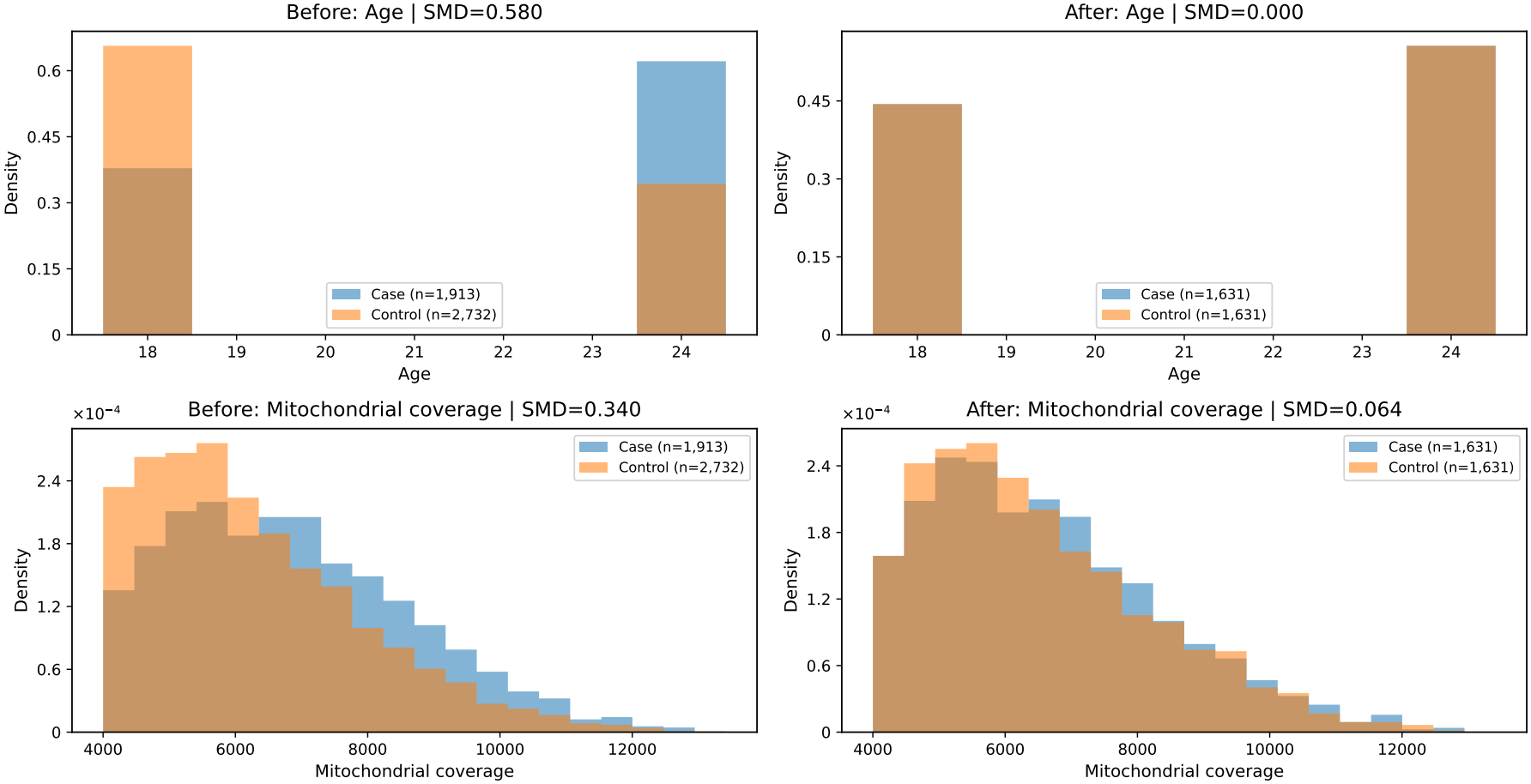
Example of age and mitochondrial-coverage matching between mutation-bearing and control microglia for Fig. 3A– C. Matching targets an absolute Cohen’s *d* ≤ 0.1 for each covariate (Methods Section 5.5.1).

**Figure S6:**
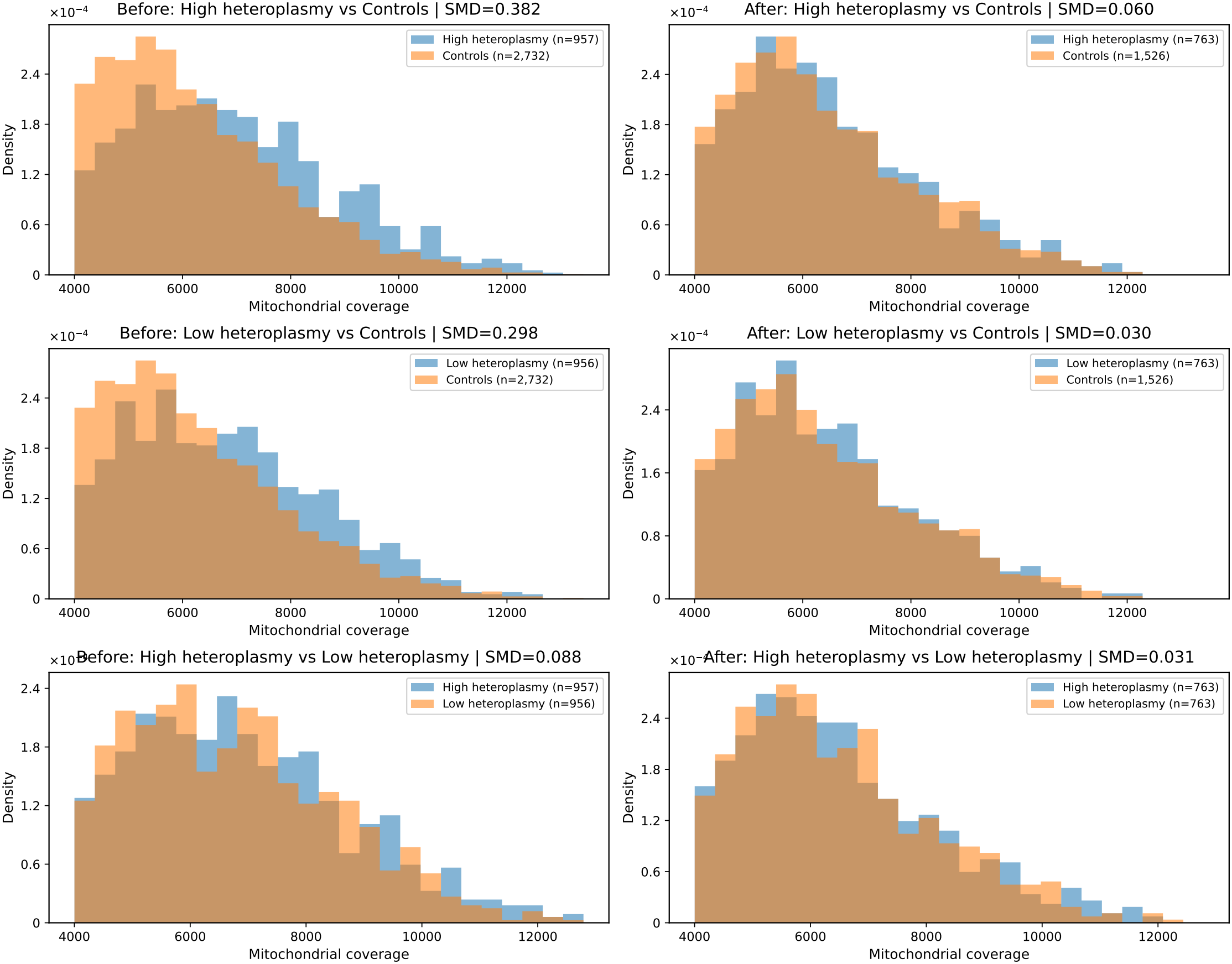
Example of mitochondrial-coverage balance before and after joint matching of controls, high-VAF cases and low-VAF cases at a target ratio of 2:1:1. High-VAF DGE results appear in Fig. 4B–D; the 3-way matching is described in Methods 5.5.2.The figures show a single illustrative match, we report median numbers of cases and controls in the main text.

**Figure S7:**
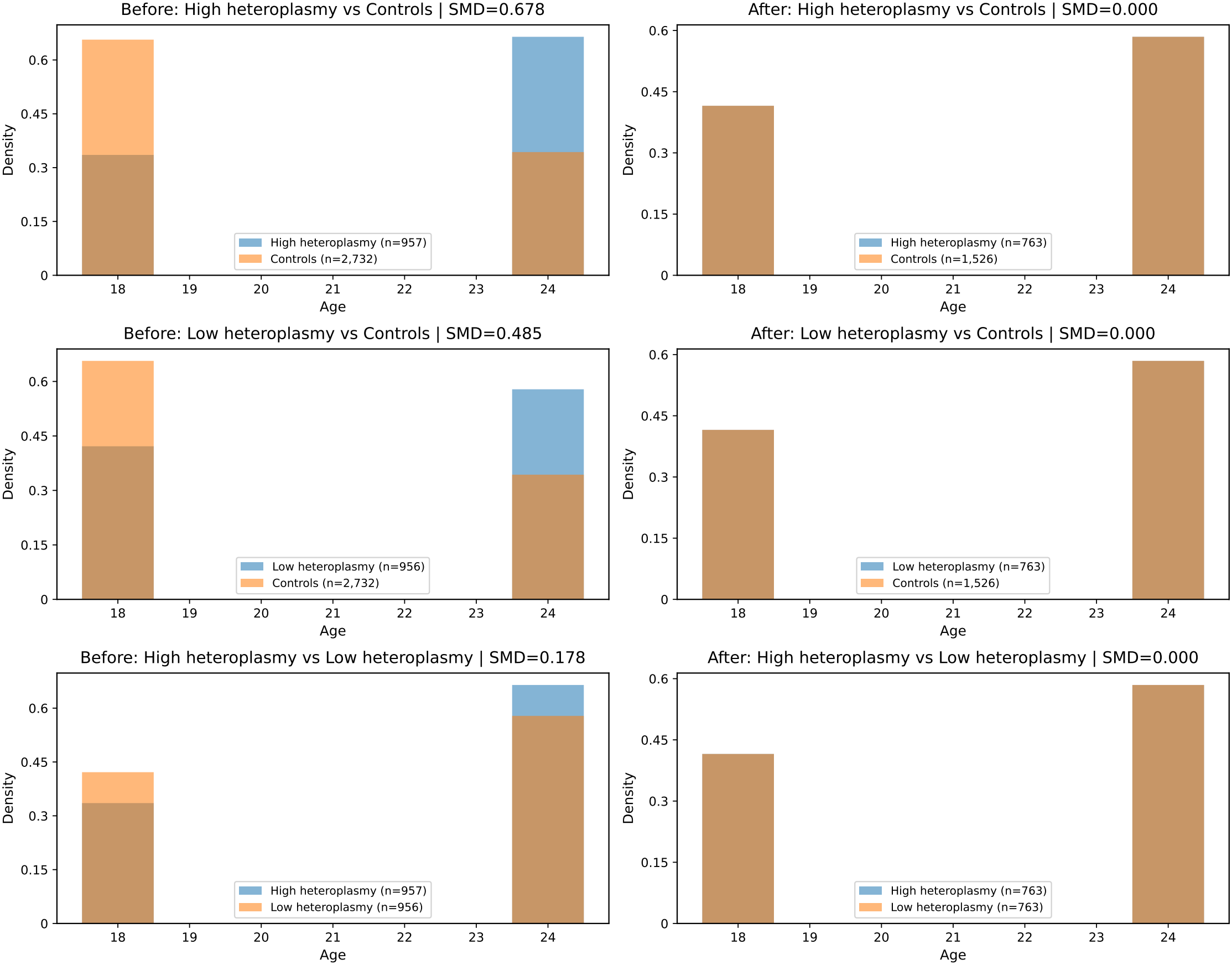
Example of age balance before and after joint matching of controls, high-VAF cases and low-VAF cases for the analysis in Fig. 4B–D. The 3-way matching is described in Methods 5.5.2. The figures show a single illustrative match, we report median numbers of cases and controls in the main text.

### S7 Donor-wise co-occurrence and VAF similarity

Figures S8 and S9 show donor-wise results underlying the pooled analyses in Fig. 4E–H (Section 3.4); both use the donor-level models in Methods Section 5.6, without averaging results across donors. Co-occurrence exceeded the null-model expectation in all eight donors when considering all variants (including indels and non-coding). VAF similarity was positive in all eight donors for all variants and for transversion SNPs, both within cells and within genes and cells. For transitions, the corresponding counts were seven of eight and eight of eight donors. Holm correction for twelve tests was applied within each donor. Individual adjusted significance varied across donors, a significant result is highlighted by a full diamond marker on the plots.

**Figure S8:**
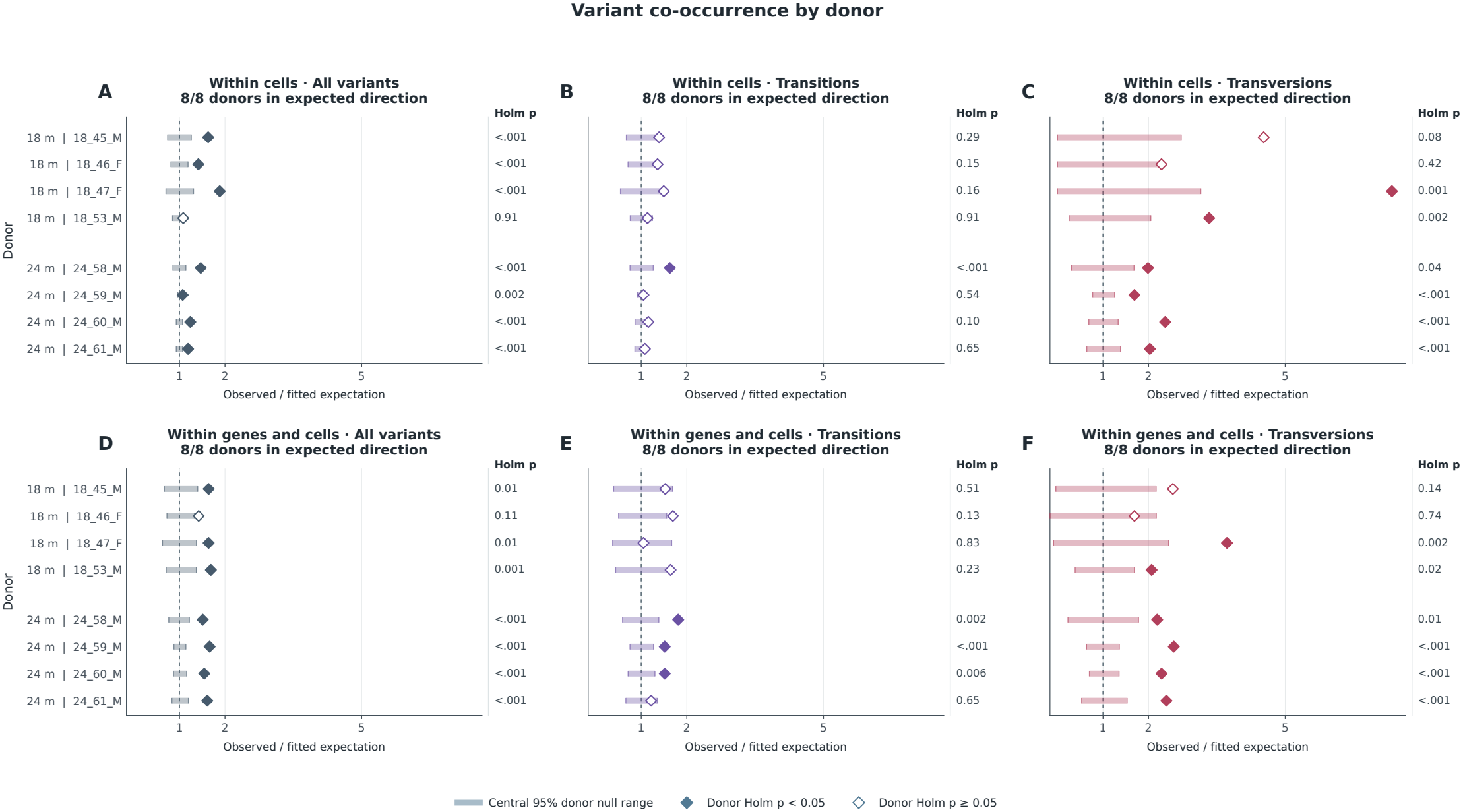
Mitochondrial variant co-occurrence by donor. A–C) Within-cell co-occurrence for all variants, transition and transversion SNPs, respectively. D–F) Corresponding co-occurrence within genes and cells. Diamonds show observed counts divided by the donor’s fitted null expectation. Horizontal segments show central 95% donor null ranges. Main-text pooled resultsin Fig. 4E–F; model definitions and donor-wise testing in Methods Sections 5.6.1.

**Figure S9:**
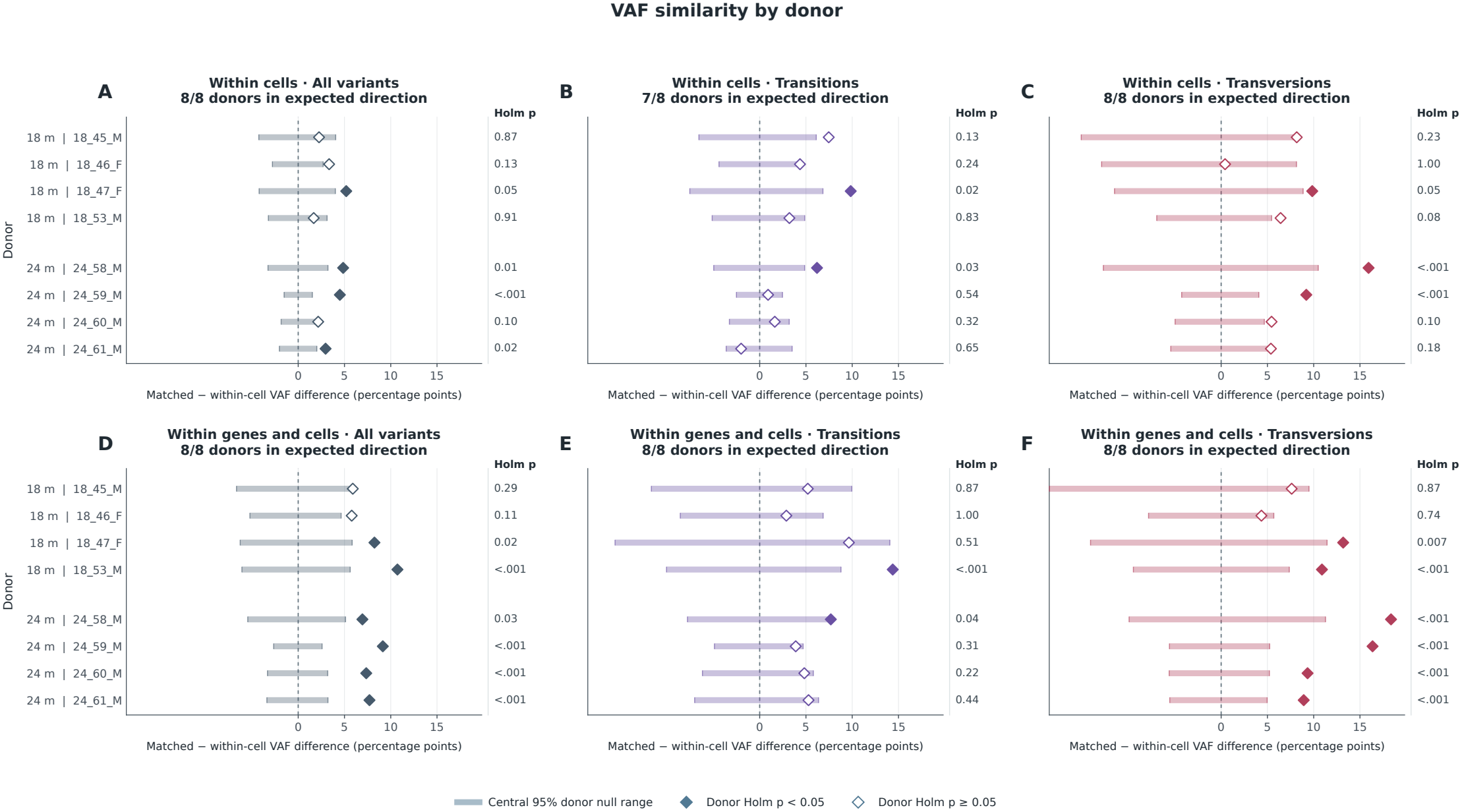
Mitochondrial VAF similarity by donor. A–C) Within-cell comparisons for all qualifying variants, transitions and transversions, respectively. D–F) Corresponding comparisons restricted to variants in the same gene and cell. Diamonds show 100(*R*_*d*_ − *W*_*d*_) percentage points, where *W*_*d*_ is the mean absolute within-cell VAF difference and *R*_*d*_ is the cross-cell reference matched by donor and variant class (and by gene in D–F). Positive values indicate greater within-cell VAF similarity. Horizontal segments are central 95% within-donor permutation ranges of the same difference. Pooled results in Fig. 4G–H; pair matching, VAF permutations and donor-wise testing are described in Methods Sections 5.6.2.

